# Two human INO80 complexes cooperate to slide and space nucleosomes

**DOI:** 10.64898/2026.12.21.775704

**Authors:** Adam S.B. Jalal, Bowen Zhang, Rafael Ayala, Elizabeth A. McCormack, Michael T. Skehan, Xiaodong Zhang, Dale B. Wigley

## Abstract

The INO80 complex catalyses sliding and spacing of nucleosomes and has critical roles in DNA repair. Previous studies have shown that nucleosome sliding by INO80 requires two complexes acting cooperatively but structures to date have only been determined with a single INO80 complex bound. Here, using cryoEM, we capture and determine a variety of structures with two INO80 complexes bound to a single nucleosome. Multiple conformations are observed in different nucleotide bound states that likely represent different steps on the sliding pathway. The INO80 complexes show a division of labour, binding in an asymmetric manner to cooperate in sliding and spacing of nucleosomes. One complex senses DNA length and the other drives DNA translocation, but the two complexes go further in acting synergistically to slide the nucleosomes. Our structures suggest a mechanistic model in which INO80 slides nucleosomes by transiently “storing” the energy of ATP hydrolysis in an underwound DNA segment at the entry site. The histone core then slides onto this region, restoring canonical DNA twist and facilitating directional sliding. This model is conceptually distinct from current nucleosome sliding models and resolves key limitations when DNA energetics and deformability are considered.

## Introduction

The organisation of chromatin is critical for all aspects of genome regulation and repair in eukaryotes. Chromatin remodelling enzymes (*1*) control the sliding of nucleosomes to new positions and their spacing, which play an essential role in gene regulation (*2*) and DNA repair (*3*). Due to the helical structure of DNA, any sliding of DNA around nucleosomes will have consequences for supercoiling. Two prevailing models account for this but in different ways - the bulge/loop propagation and twist defect models, both of which have strengths and weaknesses (**Fig. 1**, reviewed in *4, 5*). The bulge/loop propagation model (**Fig. 1A**) proposes that translocation by the motor does not result in sliding initially but instead creates a bulge or loop on the nucleosome which then subsequently reassociates in a wave around the histone core to result in sliding. This implies a likely motor translocation step size of one base pair per ATP but a larger step size for sliding as the loop propagates around the wrap. Although some biochemical data appear to support this model, no structural data on any remodeller has been able to trap an intermediate. The twist defect model (**Fig. 1B**) proceeds in small (one or a few base pair) translocation steps, that introduce twist defects locally at the position of the motor, usually located at Superhelical location 2 (SHL2) on the nucleosome wrap. As additional twist defects are introduced at each ATPase cycle, the tension is relieved by spontaneous sliding across the surface of the histone core. Thus, although the motor translocation step size is (usually) one base pair per ATP, the sliding steps can occur singly or a few at a time. Biochemical and structural data support this model, especially for motors bound at SHL2. Although the sliding is usually viewed from the DNA perspective, with DNA sliding over a stationary histone core, an alternative involves the histone core rotating against stationary DNA (**Fig. 1C**). In both cases, the DNA would writhe around the histone surface with consequential changes in DNA supercoiling as a result. The main distinction is that with a rigid body rotation of the histone core, the entire double wrap could slide simultaneously, with no constraint on step size which may instead be regulated by nucleosome positioning preference particularly for strong positioning sequences like the Widom 601 (*6*) that could favour a periodicity of ∼10 single base pair steps at a time.

**Figure 1.**
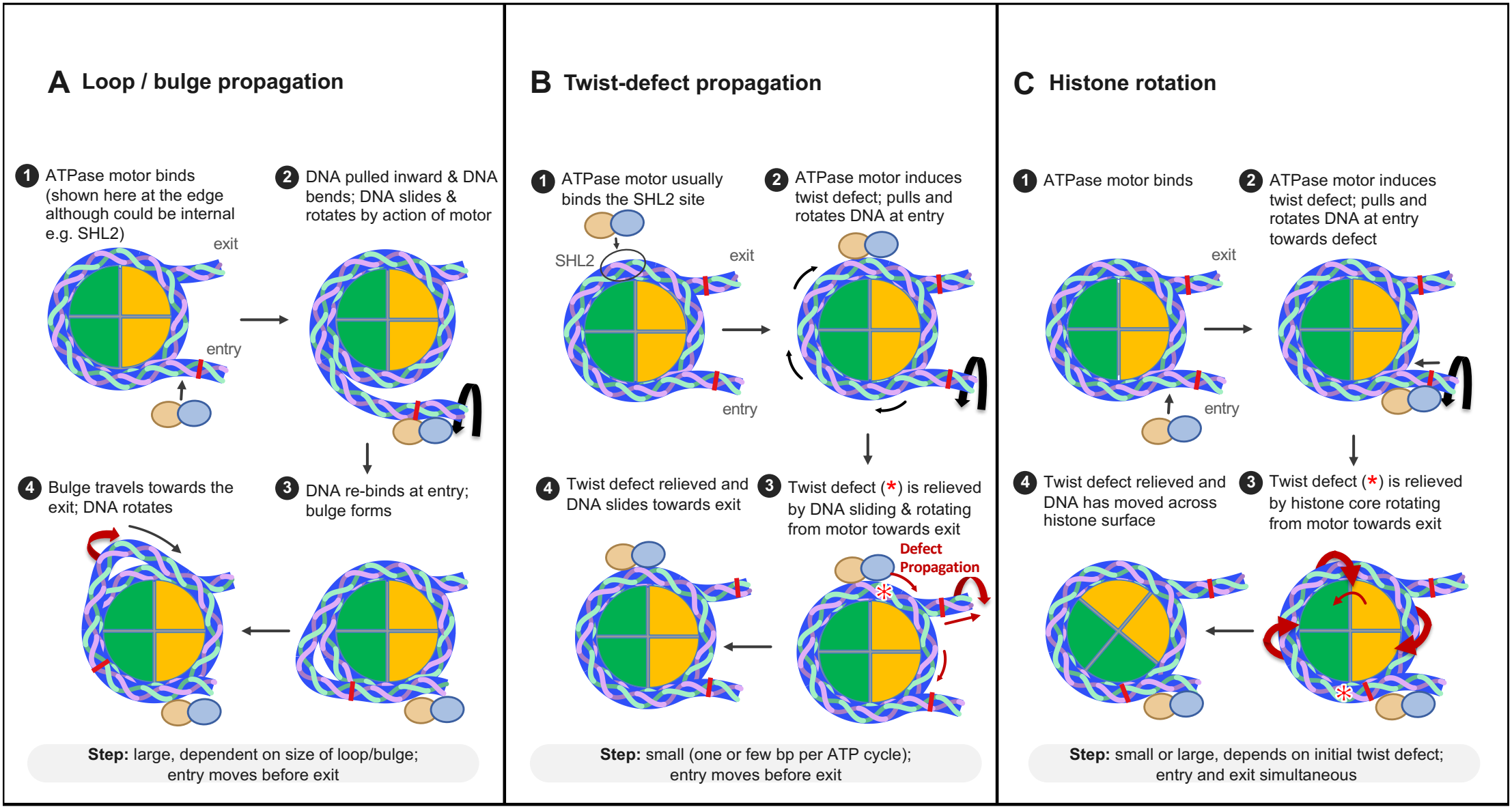
– Mechanisms for nucleosome sliding All models involve relieving the twist created by a fixed linear motor translocating along one strand of the helical DNA duplex. This twist (supercoiling) can be dealt with in a number of different ways - three are shown here. **A)** Loop/bulge propagation model adapted after (*57*). The example shown has the motor binding at the edge of the nucleosome but a similar model could work with a loop spooled out for a motor bound at SHL2. The mechanism involved a loop of DNA extruding from the nucleosome which then reanneals to the wrap. The twist then drives the movement of the loop around the nucleosome. **B)** Twist defect model adapted from (*5*). Small steps by the motor (1 or 2 bp) create a twist defect. As the defect forms, DNA slides from the entry site across the histone core towards the motor.. To relieve the defect, the DNA slides and rotates away from the motor towards the exit site. Hence sliding of entry DNA precedes sliding of exit DNA. **C)** Histone rotation model. Similar to twist defect except the defect is relieved by the histones rotating along fixed DNA rather than the histones being fixed and DNA rotating and sliding. The DNA rotates around its helical axis rather than sliding across the histone surface. The register of the DNA changes simultaneously across each of the base pairs of the DNA wrap. For a motor located at SHL2, a constraint would likely be placed to constrain the defect to 1 or at most a few base pairs from energetic considerations. If located at the edge, a larger defect covering more bases could, in principle, be accommodated that could result in a larger step size. The figure shows an example of approximately one turn.

INO80 slides nucleosomes (*7*) but also spaces them evenly on DNA fragments (*8*). The related complex in humans (*9*) comprises a multiprotein core of subunits that are conserved in yeast along with a group of accessory subunits that are species-specific. The main Ino80 subunit is a helicase superfamily 2 (*10*) double-strand DNA translocase. Several subunits are involved in regulation of nucleosome sliding by INO80. For example, the Arp5/Ies6 module and the Ies2 subunit make intimate contacts with the nucleosome (*11, 12*) and couple ATPase to sliding (*13–16*) but determining more precise mechanistic roles has been enigmatic.

Biochemical and structural studies of purified INO80 complex have revealed key differences compared to other remodellers suggesting it may operate in a distinct manner (*17–19*). For most remodellers, the canonical binding site for the translocation motor has been mapped at an internal site within the nucleosome wrap (superhelical location 2 (SHL2)) that has been confirmed by cryoEM structures (reviewed in *20*). By contrast, elegant footprinting and crosslinking data, together with structural studies, have revealed that the motor of INO80 sits outside the wrap at SHL6/7 (*8, 11, 12*) which explains why it is not regulated by interaction with histone H4 tails like other remodellers (*8, 11*). Furthermore, the complex contacts DNA well beyond the nucleosome (*21*) and appears to monitor DNA length ahead of the complex (*22–25*). INO80 uses this sensing function to determine sliding directionality (*26*). For substrates with less than 100-120bp of total flanking DNA, the nucleosome is repositioned to the centre of the DNA fragment. Nucleosomes on longer DNA fragments are slid to be distributed in the region that is bounded by 50-60bp of DNA from either end (*26*). *In vivo*, nucleosomes are not usually located near to DNA ends (unless at DNA breaks prior to repair) so this sensing function is more likely related to the ability of INO80 to space nucleosomes on DNA (*8*) or move them away from DNA lesions such as ssDNA gaps (*27*) or double-strand breaks.

Although many remodellers appear to function as monomers (*28, 29*), sliding of a single nucleosome by INO80 requires cooperative activity of a pair of complexes (*26*). Both the binding and sliding of nucleosomes by INO80 are cooperative with Hill coefficients close to 2, and the stoichiometry of sliding peaks at a ratio of two INO80 complexes per nucleosome. Gel mobility shift assays for nucleosomes show a shift when a single INO80 complex binds followed by a supershift when a second INO80 binds. By contrast, similar experiments with another INO80 family member (SWR1), that contains several subunits in common with INO80 (*17*), show this acts as a monomer with the motor located at the canonical SHL2 position (*29, 30*). Finally, low resolution negative stain electron microscopy directly shows two INO80 complexes bound to a single nucleosome (*26*). Some other chromatin remodelling complexes have also been proposed to act cooperatively on the basis of biochemistry (*31, 32*) or have been visualised directly with two complexes bound to a single nucleosome (*31–34*), although an understanding of how these dimeric complexes might cooperate has remained elusive.

To complicate things further, all INO80 structures to date show a single INO80 complexed with a nucleosome (*11, 12, 16*). Consequently, extensive biochemical data have been interpreted on the basis of those structures resulting in multiple models for nucleosome sliding by monomers of INO80. In order to try to address this issue, we used a nucleosome with longer overhangs (65N25) to represent more closely the situation for a nucleosome *in vivo*. Although we still see a proportion with a single INO80 complex bound to the nucleosomes, we now also observe structures with two bound. Analysis of data with different nucleotides provides snapshots of structural intermediates on a catalytic pathway for nucleosome sliding by a cooperative pair of INO80 complexes. A re-evaluation of existing biochemical data in light of these new structures provides an explanation for a number of previously unexplained observations.

## Results

### Two Ino80 complexes bound to a 65N25 nucleosome and ADP.BeF

To capture the ATP-bound state of the complex, we used a non-hydrolysable ATP analogue (ADP.BeF), without the use of chemical crosslinking. In addition to particles containing a single INO80 complex bound to a nucleosome (**Supplementary Figs S1-S5**), our data also contained a significant proportion with two INO80 complexes bound (**Figs. 2A & 2B, Supplementary Figs S1, S2, S4, S6 & Supplementary Table S1**). The first immediate surprise is that each of the INO80 complexes adopts a completely different conformation. Although the motor domains of each Ino80 subunit are located on the DNA overhangs either side of the nucleosome core, they are positioned at different superhelical locations (SHL7/8 and SHL-9, see **Supplementary Fig. S7** for SHL definitions). The two motors adopt very different conformations (**Supplementary Fig. S8**), with the one bound to the longer DNA overhang (at SHL7/8) having density for a bound nucleotide at the expected location, although the limited resolution of this domain cannot distinguish between ADP and ADP.BeF (**Fig. 2C, Supplementary Figs. S4 & S6**). This motor also differs from the other in that there is a helix from Ies2, also seen in other monomer structures (*11, 12*) lying in the major groove of the DNA adjacent to the motor (**Fig. 2A & 2C**). Ies2 is required for nucleosome stimulated ATPase activity (*13–15*). The other motor, located at SHL-9 on the shorter DNA overhang, is in a conformation that is much more open than even the ADP-bound state and does not contain a bound nucleotide, despite the presence of ADP.BeF, so appears to have been inactivated (**Fig. 2D**) (see below) – a requirement for two motors working simultaneously on a single nucleosome (*26, 34, 35*).

**Figure 2.**
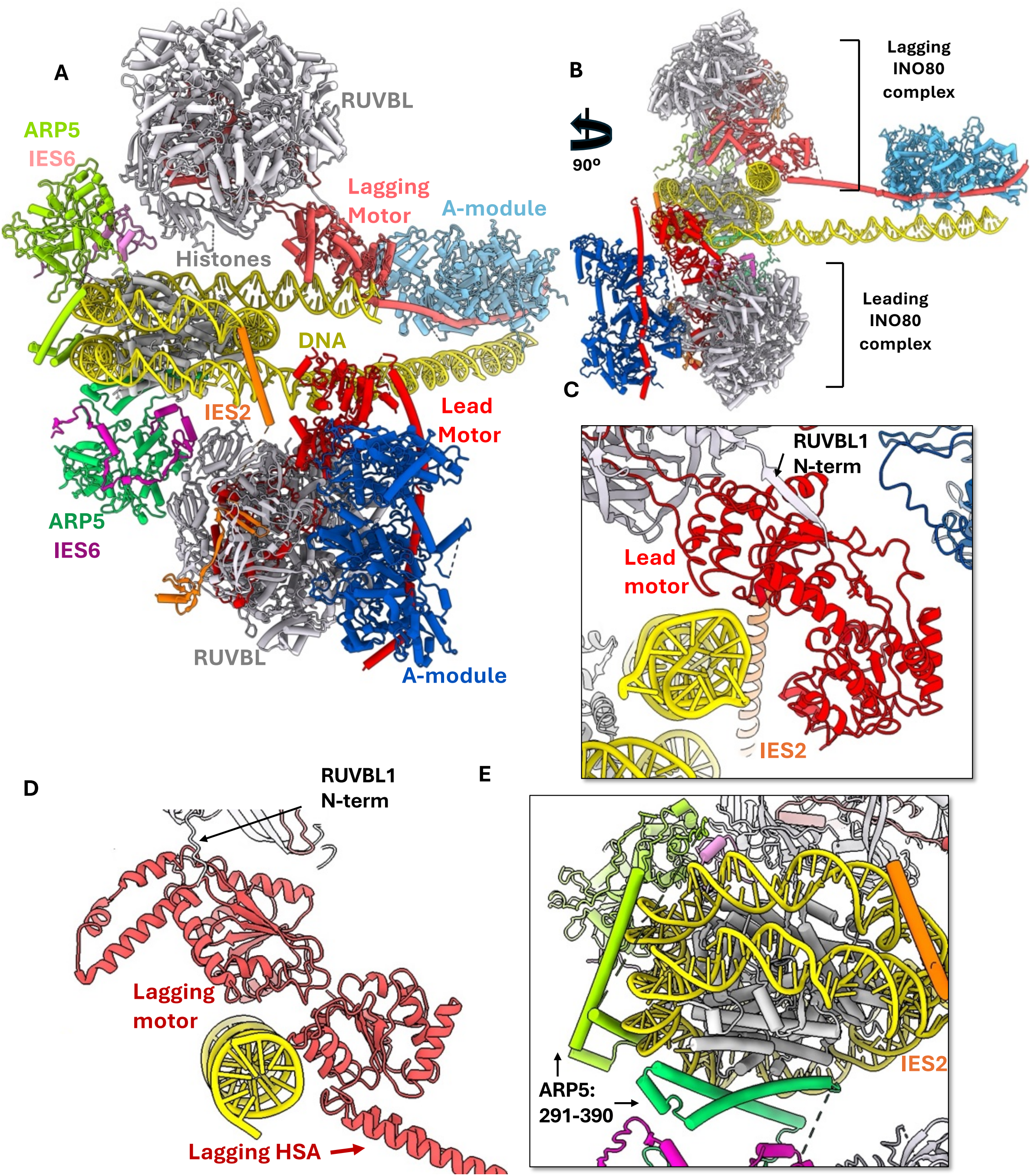
– Structures of INO80 complexes bound with ADP.BeF to a 65N25 nucleosome. A) The leading INO80 complex sits at SHL7/8 of the entry site DNA with the A-module (containing Arp4, actin & Arp8 bound to the HSA helix of the INO80 subunit) pinned back alongside the RvbL hexamer and the motor domains. The lagging complex sits at SHL-9 on the exit DNA with its A-module binding *in trans* across to the entry site DNA at SHL12-SHL14. **B**) View rotated 90 degrees to (a). **C**) The lead motor is in a closed conformation and binds nucleotide (see also Supplementary Data Fig. S8). **D**) The lagging motor is pinned open by the HSA helix of the A-module and is unable to bind nucleotide (Supplementary Data Fig S8). **E**) The nucleosome is cradled by contacts with Arp5/Ies6 from both INO80 complexes. The leading complex contacts through Arp5 contacts with the DNA wrap, while both Arp5 and Ies6 contact the DNA from the lagging complex. There are almost no contacts with the histone core.

Previous biochemical data, using a mutant INO80 complex with a motor that is deficient in ATPase activity (*26*), showed that, although an INO80 dimer is required for sliding, a single active ATPase motor is both necessary and sufficient. However, this motor needs to be in a specific position termed the “lead” motor. The active motor in the ADP.BeF structure is located at SHL7/8 on the overhang onto which the nucleosome will slide, so we assign this as the lead motor. The polarity of this lead motor on the translocating strand1 means that it pulls DNA towards the nucleosome at this entry site. The deactivated motor (lagging complex) is located at SHL-9 on the DNA exit site on the opposite side of the nucleosome.

Perhaps the most striking asymmetry between the two INO80 complexes is in the actin-binding modules (A-modules) (**Figs. 2A & 2B**). In the lead motor, the module is folded back against the motor domains and makes no contact with the DNA but instead makes extensive interactions with the lead motor and the RvbL hexamer of the lead complex. In the lagging motor complex, the A-module extends out and reaches across to bind to the longer DNA overhang, ahead of the lead motor, suggesting a role in sensing the length of the incoming DNA during sliding by acting in *trans* to the lead motor. A DNA sensing role has been suggested from biochemistry (*23*) and structures (*22, 24*) of a single yeast INO80 complex bound to a nucleosome but this is to the same DNA overhang (*cis*) as the active motor, as also seen for the human INO80 monomer complexes (*16*). Relocation of the lagging A-module from *cis* to *trans*, accompanied by displacement of the lead INO80 A-module from DNA, appears to be a part of the assembly process from monomer to dimer. The interaction of the A-module with the longer DNA overhang in *trans*, pins the N-terminal domain of the lagging motor open (**Figs. 2B & 2D**) rendering it incapable of undergoing the conformation changes that normally occur during ATP-driven translocation, thereby inactivating this motor and preparing the complex to initiate translocation.

The interaction of each of the Arp5/Ies6 modules with the nucleosome is also quite different in the lead and lagging complexes, although it is extensive in both cases making interactions with the DNA wrap (**Fig. 2E**). Regions of Arp5/Ies6 that were disordered in our earlier monomer structures (*11*) (residues 291-390) have become ordered and interact with the DNA but in quite different ways to cradle the bound nucleosome.

The overall conformation of the DNA is close to that expected for a canonical nucleosome with extended overhangs, with the exception of the SHL6 and SHL-6 interaction sites at the entry and exit sites which have been peeled away slightly from the nucleosome surface, close to where the H3 tails emerge between the gyres. Taken together, these features suggest that this structure likely represents a state that is ready to initiate translocation. However, we sought other nucleotide-bound states to try to piece together a mechanistic pathway.

### Multiple states of two INO80 complexes with 65N25 and ADP

In the presence of ADP (but again without chemical crosslinking), nucleosome containing particles that contained a single INO80 complex were still present (**Supplementary Figs. S1, S3-S5**), but the majority (>60%) have two INO80 complexes bound (**Supplementary Figs. S1, S3, S4, S6 & Supplementary Table S1**). Several different conformations are observed but the INO80 components are broadly similar to one another. Three distinct conformations have been refined at sufficient resolution to resolve all the major domains/modules, with two conformations being more similar to one another (State 1 (**Fig. 3**), State 2.1 and State 2.2 (**Fig. 4**)). The most significant difference compared to the ADP.BeF bound structure is that the lagging A-module is now relocated to a position close to the A-module of the lead complex in all three states (**Figs. 3 & 4)**. None of the motors in any of the states are engaged fully with the bound DNA but are instead all in extended, open structures that are inactivated (**Supplementary Fig. S8**).

**Figure 3.**
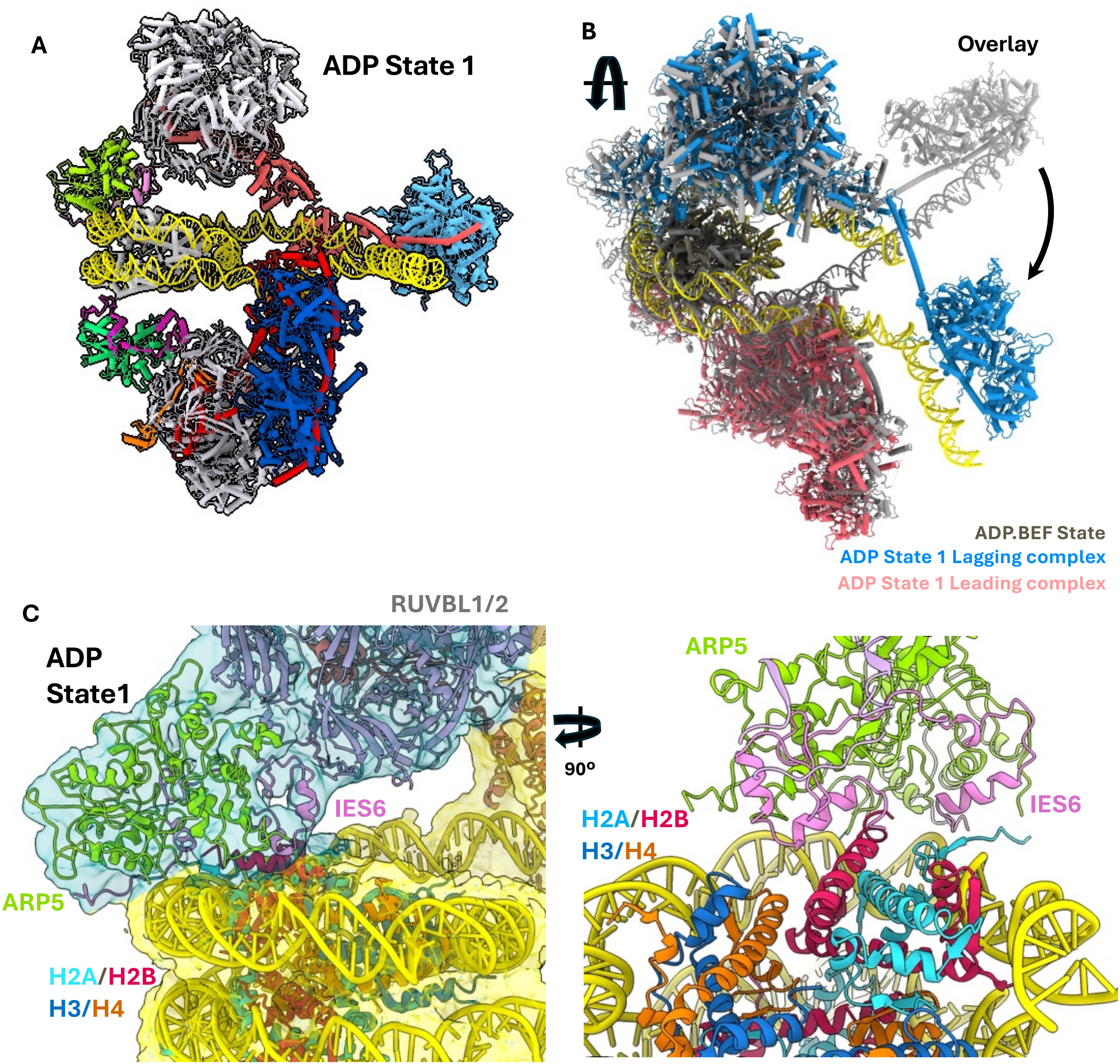
- Structure of ADP State 1. A) ADP State 1 – the nucleosome has been rotated by ∼40 degrees compared to all other states (see Fig. 5, Supplementary Data Fig.S9). The Arp5/Ies6 module of the lagging complex is now in position to engage the histone core (see panel (c)). Arp5 residues 291-390 of both subunits release the DNA wrap and become disordered but contacts between the main body of the Arp5 subunits make minor contacts with the DNA. **B)** In ADP State 1, the lagging A-module undergoes a significant reorientation compared to the ADP.BeF structure, creating a significant bend in the entry site DNA. This also creates a strong grip on the entry site DNA as it wraps around the lead motor. **C)** Detail of the lagging complex Arp5/Ies6 interactions with the histone core. A significant interface is formed with the H2A/H2B dimer at the exit site (density boundary is overlaid). The interface is stabilised further by interactions with the DNA wrap.

**Figure 4.**
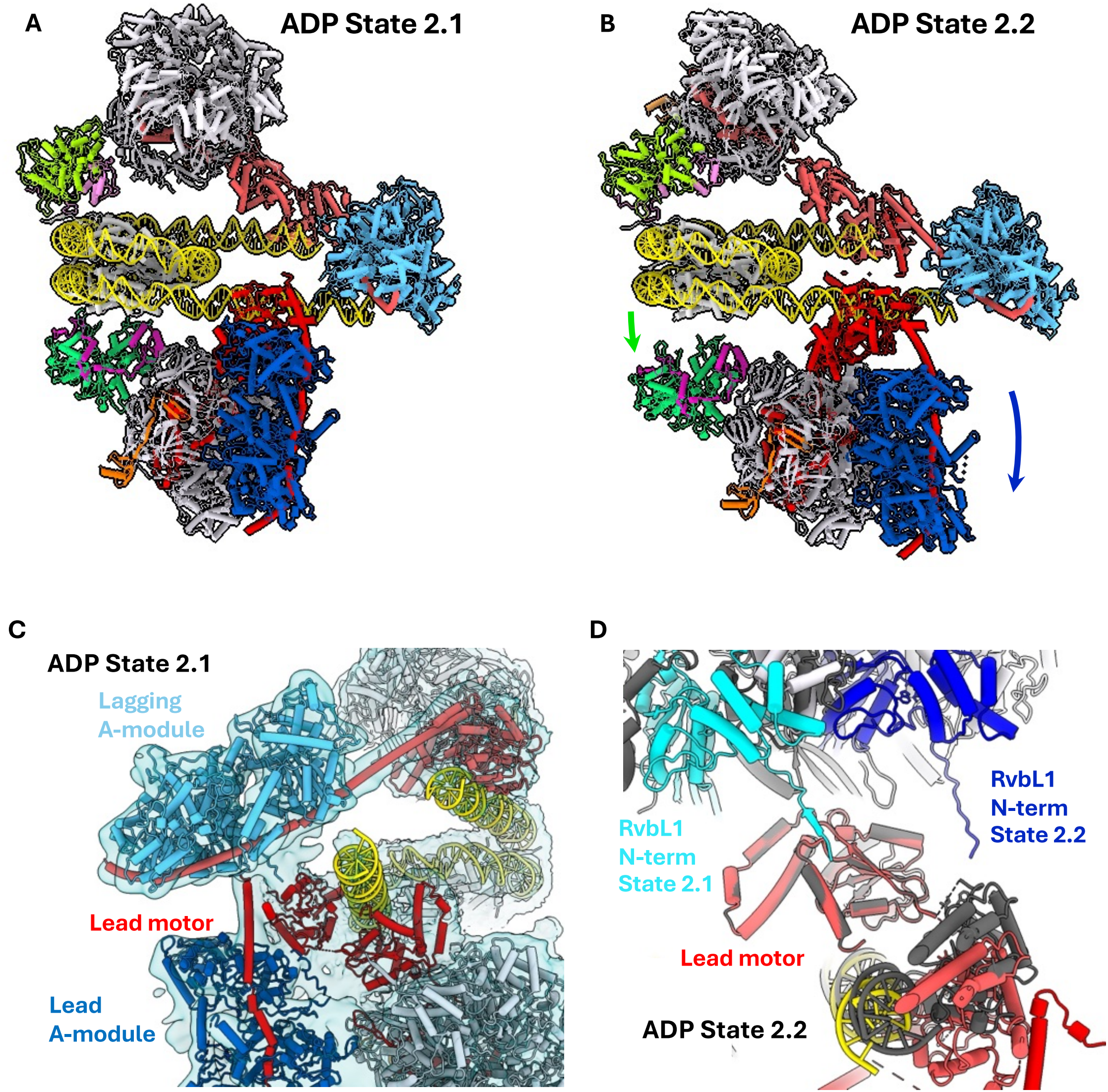
– Structures of ADP States 2.1 and 2.2. A) State 2.1 – The nucleosome is in the same rotational position as the other structures except for State 1 (see Supplementary Data Fig. S9). The entry site DNA has been released by the lagging A-module. The lagging A-module now interacts instead with the lead motor via the N-terminal region of Arp8 (see panel (c)). Arp5/Ies6 contacts with the nucleosome are very much reduced and confined to the DNA wrap. **B)** State 2.2 – Similar to State 2.1 except the lead A-module has shifted (indicated by blue arrow). This releases the N-terminus of one of the RvbL1 subunits from an interaction with the lead motor. Arp5/Ies6 contacts with the nucleosome are reduced further (green arrow) from those in State 2.1. **C)** State 2.1 – The lagging A-module has released the entry site DNA and now interacts directly with the lead motor via Arp8. **D)** State 2.2 – The lead A-module shifts position slightly to release the N-terminal lead motor domain. This also causes the N-terminus of one of the RvbL1 subunits to release the C-terminal motor domain, thus unlocking both lead motor domains. The structures are superimposed on the C-terminal lead motor domain.

**Figure 5.**
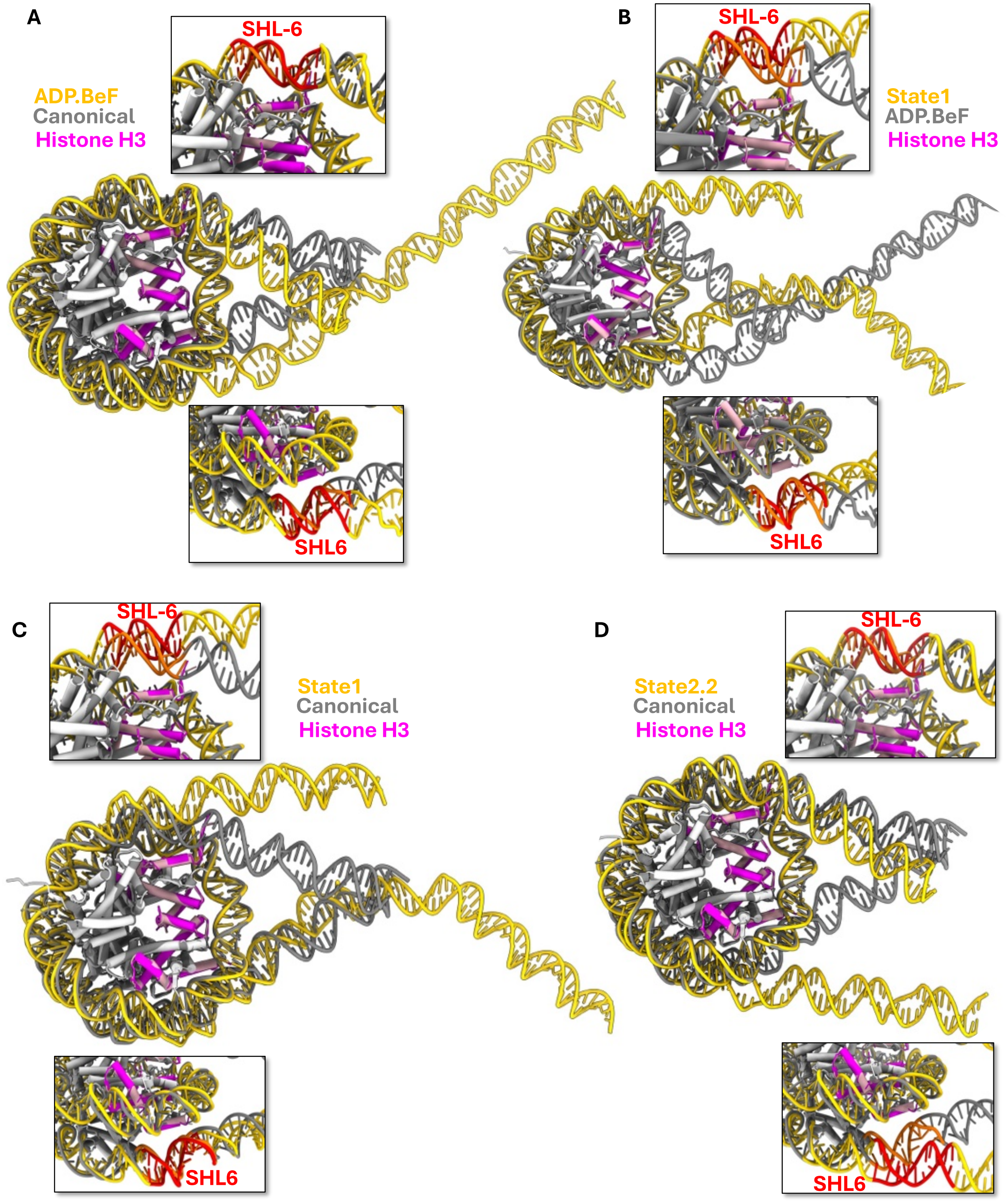
– Nucleosome conformation at different stages of sliding. A model for a canonical Widom 601 65N25 nucleosome was modelled with ends extended to reflect the DNA overhangs. Histone H3 subunits highlighted in magenta for reference. Insets focus on the SHL6 and SHL-6 contacts at the entry and exit sites. **A**) Canonical vs. ADP.BeF, **B**) ADP.BeF vs State 1, **C**) Canonical vs. State 1, **D**) Canonical vs State 2.2.

**Figure 6.**
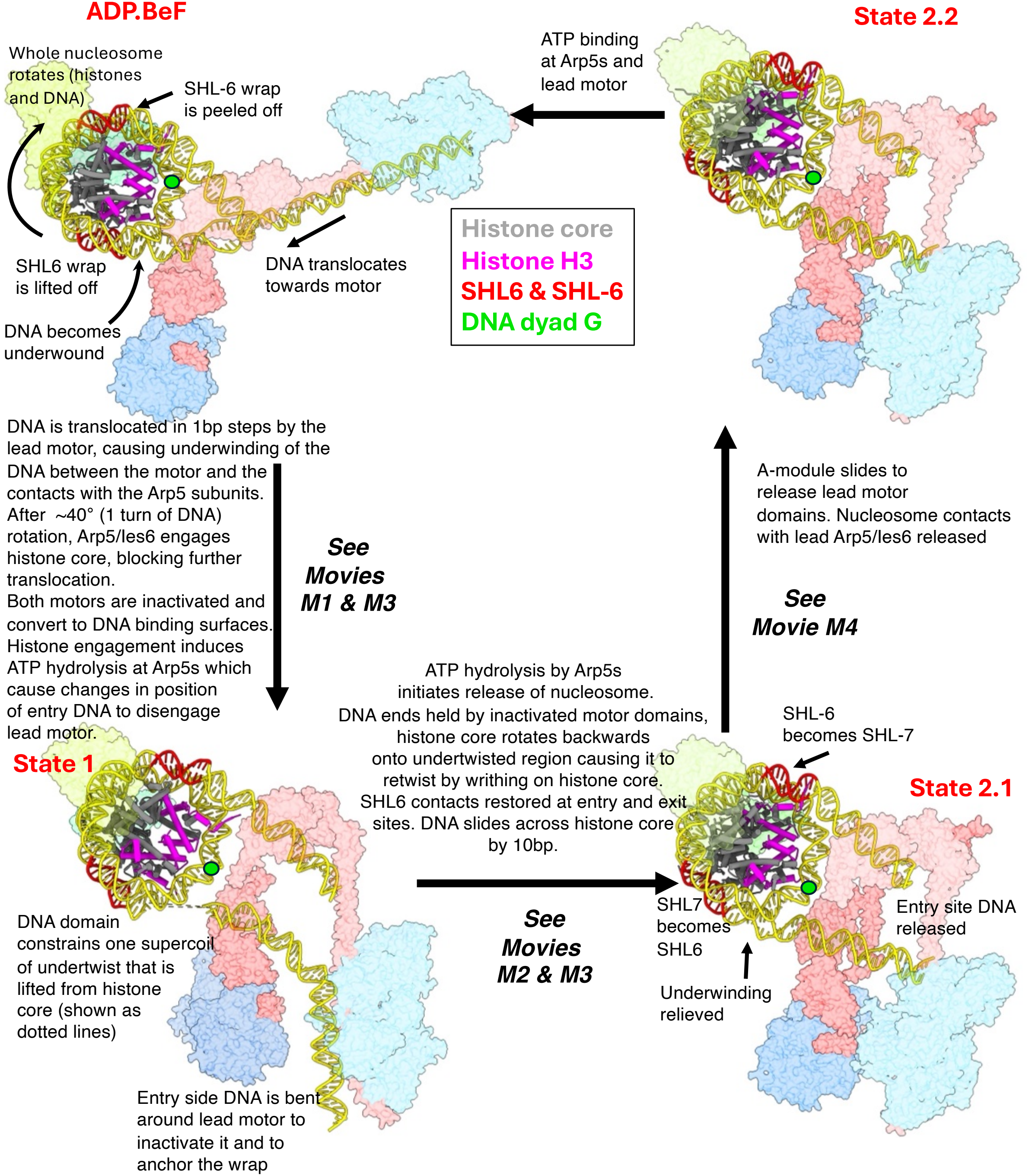
– Mechanism of sliding. A sliding mechanism based on the minimal four states we observe. It is likely that other states exist with different nucleotide states at different ATP-binding sites. These may provide intermediates in the cycle that we are currently unable to visualise but our current framework provides a mechanistic pathway. The different steps are illustrated by Supplementary movies M1-M4 which should be viewed in combination with the figure.

Strikingly, in State 1, the nucleosome has been rotated by approximately 40 degrees in the plane of the wraps compared to the ADP.BeF bound structure (**Supplementary Fig. S9**). The resolution of the nucleosome density was sufficient to confirm both the histone positions and DNA register to confirm this rotation (**Supplementary Fig. S8**). The rotation causes the SHL-6 contact with the histone core to become unwrapped at the exit path as it runs across the inactivated lagging motor (**Fig. 5**). Although the DNA path at SHL6 tracks the surface of the histones, these are not in contact and the DNA is peeled slightly from the surface (**Fig. 5**). This rotated nucleosome position is stabilised by contacts with the Arp5/Ies6 that now makes intimate contacts with the histone core and the DNA wrap (**Fig. 3C)**. This is the only structure in which we observe contacts between Arp5/Ies6 and the histone core, suggesting a tight and specific interaction. An additional consequence is that an extra turn of DNA has been pulled over the lead motor and shortens the DNA length between the motor and the lagging A-module (**see Fig 3B and Discussion**), causing the DNA to twist and curve around the N-terminal motor domain as the A-module docks into its new location (**Figs. 3A & 3B**). This sterically blocks the lead motor from closing and thereby inactivates it.

By contrast, in States 2.1 and 2.2, the histone core is in a similar rotational state to that in the ADP.BeF bound structure. In both states, the Arp5/Ies6 nucleosome contacts are reduced compared to either State 1 or the ADP.BeF structure (**Figs. 2A, 3A, 4A & 4B)**. Additionally, the entry site DNA has been released from the A-module in States 2.1 and 2.2 (**Supplementary Fig. S9**). After releasing the entry site DNA, the lagging A-module is then held in place by interactions of the N-terminal region of Arp8 and the motor of the lead complex (**Fig. 4C**). In State 2.2, the Arp5/Ies6 modules release the nucleosome further (**Figs. 4A & 4B**), and the lead A-module has moved slightly, releasing contacts with the N-terminal domain of the lead motor compared to State 2.1. The A-module contacts are instead mediated by the actin subunit with one of the RvbL2 subunits and the insertion domain of the INO80 motor (**Figs. 4A & 4B**). Additionally, contacts between the N-terminal residues of one of the RvbL1 subunits and the C-terminal lead motor domain, observed in all other structures of human INO80 complex (*11, 16*) and all other complexes in the structures presented here, are also broken (**Fig. 4D**). As a consequence, the A-module remains constrained but the conformational constraints on the lead motor domains are released.

### A mechanism for nucleosome sliding by INO80

As pointed out previously (*17, 34, 35*), two monomers acting either side of a nucleosome would be in conflict unless one were inactivated. The structures we present here reveal an asymmetric interaction with the nucleosome and show exactly how one monomer has been inactivated in regard to translocation but instead serves in a different role to complement the active translocation motor.

Analysis of the four states we observe in the different samples allows us to propose a mechanism for nucleosome sliding in which these states are key intermediates (**Fig. 6**). In brief, once two INO80 complexes have assembled on a nucleosome, the active translocating structure is represented by the ADP.BeF complex. The lead motor translocates duplex DNA towards the bound nucleosome using ATP-dependent single base pair steps as described for other remodeller complexes (*36*). Due to the helical nature of DNA and the spatial constraints of the motor domain imposed by the RuvBL hexamer, DNA translocation results in DNA being pulled towards the nucleosome accompanied by DNA twisting. Consequently, the DNA becomes extended and underwound due to the formation of a topological supercoiled domain (*37*) between the motor and the nucleosome wrap that is driven by multiple ATP hydrolysis steps. The increased length of the translocated DNA is accommodated by a rotation of the nucleosome by about 40 degrees in plane, equivalent to one turn (∼10 base pairs) of DNA translocation (see below). At this point, the histones become aligned to engage with the Arp5/Ies6 subunits of the lagging INO80 complex (ADP State 1). The Arp5/Ies6 module locks onto the histone core and the contacts with the DNA wrap are relaxed. This interaction locks the nucleosome, preventing further rotation, and although both complexes maintain a grip on the DNA overhangs across their (both now inactivated) motor domains (ADP State 1), their grip on the DNA wrap is reduced. Release of the histone core by the lagging Arp5/Ies6 (ADP State 2.1, see Discussion below) allows spontaneous rotation of the histone core towards the lead motor, to relax the underwinding of the translocated DNA segment as the DNA wrap writhes around its helical axis across the histone surface. When complete (after approximately 10bp), this sliding restores canonical histone contacts at both the entry and exit sites of the wrap, relieves the undertwisting, and has slid the nucleosome by one turn along the DNA. Transition to ADP State 2.2 loosens interactions with the nucleosome further and also releases constraints on the lead motor domains. Fuller details of this process are provided in **Fig. 6** and in the discussion below.

Structural studies using nucleotide analogues can only trap intermediates in solution that are in equilibrium and in low energy states. This is particularly an issue for processive enzyme reactions, such as nucleosome sliding, in which the product of one reaction becomes the substrate for the next cycle. The mechanism we propose for sliding involves multiple ATP hydrolysis steps by the lead motor to build up supercoiling tension (underwinding) in the DNA that is trapped within a topological domain between the lead motor and the nucleosome. Obviously, this is a high energy state that can only be accessed by multiple rounds of ATP hydrolysis and not by using a non-hydrolysable ATP analogue (ADP.BeF in this case). Instead, the complex binds to the nucleosome substrate in a manner that mimics the high energy state insofar as it can (by rotating the nucleosome ∼40 degrees) within the energetic landscape available to it. Thus, although the real intermediate ADP State 1 in the mechanism should contain underwound DNA between the lead motor and the Arp5/Ies6 contacts in addition to the rotated nucleosome, the state we observe is a lower energy equivalent that can be stabilised by the complex by satisfying many of the interactions without requiring the prerequisite rounds of ATP hydrolysis by the lead motor to underwind the DNA. The structure is trapped in this state because the DNA is not underwound as it would be if it had reached this point after multiple rounds of ATP hydrolysis. Nonetheless, this state provides insight into that intermediate and allows us to extrapolate to the real situation.

The mechanism of sliding that we propose involves two levels of organisation. There is no reason to suggest that the translocating lead motor acts in any different manner to that elucidated for the monomeric ISWI remodeller (*36*), involving single base pair steps for each ATP hydrolysed with an accompanying helical undertwist of the DNA. However, the structures here suggest there is an additional aspect in INO80 that involves the cooperation of two complexes to effect sliding that likely assists in forcing directionality and involves a larger step size (**Fig. 6**). After assembling with two INO80 complexes, multiple cycles of single base pair translocation by the lead motor would push DNA towards the nucleosome. Rotation of the duplex as the helical phosphodiester backbone tracks across the motor domains during translocation would create undertwisting of the DNA which could be accommodated most easily within the unwrapped DNA segment between the motor and the nucleosome, particularly when the nucleosome rotates within plane in the structure. The nucleosome rotation causes DNA to be released from both SHL6 locations - at the exit site as the DNA unwraps and at the entry site as the DNA becomes undertwisted. However, although DNA translocation has been effected by the lead motor, nucleosome sliding has not yet taken place but instead the nucleosome has rotated in plane within the complex. Consequently, the free energy from multiple rounds of ATP hydrolysis is “stored” transiently by the formation of this (energetically unfavourable) underwound DNA region. The second stage of the mechanism acts like a “worm gear drive” (*38*) to slide the DNA around the histone core but by sliding the histones along the DNA rather than the reverse, although this results in the same outcome. This sliding is spontaneous but is driven by relieving the undertwisting and restoring the histone contacts at the entry and exit sites to those of a canonical nucleosome. Because of this, such a mechanism provides unidirectional translocation as it moves from the high energy state to a more stable one.

Although there has been substantial biochemical analysis of INO80, mechanistic models derived from these studies have largely assumed a monomer is able to slide nucleosomes (and hexasomes), a view that has been endorsed by structural work showing only monomers. The dimer structures that we present here suggest some re-interpretation of some of the data may now be required. Additionally, the structures explain some biochemical data that is hard to reconcile with a monomeric model. In fact, there is a substantial body of evidence in the literature that supports, or is explained by, each of the steps of our model, much of which can distinguish between our model and those based on monomers.

With regard to the different binding modes of the nucleosome to the INO80 dimer, structural studies show that binding to INO80 monomers shows a surprisingly high degree of structural plasticity, utilising “spin rotation” of the nucleosome to accommodate a variety of different binding modes (*16*), to the extent that even hexasomes can bind with the INO80 located on the unwrapped DNA at SHL2 on the DNA just outside of the histone core (*16*). This puzzling observation is now explained by our model. Although it has been proposed that hexasomes are the preferred substrate for INO80 (*39*), elegant subsequent work has revealed that is not the case (*16*). Instead, the key aspect is binding to the DNA overhang just outside of the first contact with histones (*16*) although even that varies between yeast and human (*11, 12, 16*). The rate of nucleosome sliding by INO80 is dependent upon the length of the entry site DNA (*8, 26, 40*) which is unwrapped in hexasomes lacking the entry side H2AH2B dimer (*16*) and was not accounted for in previous studies (*39*). When compared like for like, the rates of sliding of nucleosomes and hexasomes by INO80 are indistinguishable (*16*). Nucleosome stimulated ATPase activity, however, is much less dependent upon entry length DNA (*8, 40*). This can be explained by futile cycling of DNA translocation induced rotation but the A-module of the lagging complex is unable to engage correctly with the short DNA on the entry side so ATPase activity becomes uncoupled from the subsequent histone rotational sliding step. ATPase activity, unlike sliding, is not cooperative indicating that monomers are able to hydrolyse ATP even though they cannot slide nucleosomes (*26*). Our model therefore provides an explanation for uncoupled ATPase activity, that is lacking in monomer models. Single molecule studies of INO80 (*40*) revealed an extended pausing prior to nucleosome sliding during which an engineered *Pst1* restriction site placed 18bp from the exit DNA end (within SHL-6) becomes accessible to cleavage before any DNA sliding has taken place. The model to explain this suggests DNA is pulled backwards into the monomer to displace the *Pst1* site, although no evidence is provided to show this reversal, how it takes place or why this might need to occur for sliding (*40*). By contrast, this can be explained by nucleosome rotation that we observe (**Figs. 6A-6B**) that unwraps SHL-6 at the exit DNA, exposing the histone H3 tail to destabilise the wrap (*41*), before the histones slide back along the DNA wrap (**Fig. 6B-6C**).

Additionally, hydroxyl radical footprinting changes during early steps of remodelling are also consistent with nucleosome rotation (*25*). The increased protection at SHL-2 to SHL-4 that is reported would be predicted as the nucleosome rotates across the Arp5/Ies6 surface and becomes better covered. Concomitantly, there is reduced protection for SHL-1 to SHL+2 that is proposed to result from a bulge of DNA that is pushed off the nucleosome surface (*25*). However, although the protection is reduced, the periodicity is maintained suggesting continued protection by histones on one side of the duplex, suggesting increased exposure of the DNA wrap rather than a bulge that would be exposed on all sides of the duplex. The reduced protection reverses the protection afforded by binding to INO80 to more like the pattern shown for free nucleosome. In our model, these regions that are exposed or would become exposed as the nucleosome rotates and uncovers regions that were better protected before rotation.

The initial translocation steps, that rotate the nucleosome before translocation, unwrap SHL6 and SHL-6 at the entry and exit sites. This explains why histone H3 tails affect cooperativity of sliding by INO80 (*11*) whereas deletion of the other tails shows little effect (*8, 11*). H3 tails stabilise the DNA wrap and their deletion causes unwrapping at the entry and exit points (*41*).

Deletion of the H3 tails releases the DNA wrap at SHL6 and SHL-6 so would facilitate sliding in our model by alleviating the requirement of the two INO80 complexes to cooperate, as judged by a Hill coefficient close to 2, at both the entry and exit sites. Consequently, nucleosomes lacking H3 tails are remodelled more efficiently by INO80 than canonical nucleosomes (*8*). This is not explained by monomer models. Additionally, H4 tails regulate many remodellers that bind at the SHL2 location (*42–45*) but do not affect sliding by INO80 (*8, 11*) which is bound at a location that is distant from the H4 tails.

Evidence for the significance of the Arp5/Ies6 interactions with the histone core in ADP State 1 (**Fig. 3C**) comes from several studies. Biochemical data show that Arp5 protein binds H2A/H2B dimers and Arp5/Ies6 binds to nucleosomes (*11*). The only Arp5/Ies6 contacts with histones are those we observe in ADP State 1 and these are similar to those described for yeast INO80 on the basis of structural (*12*) and biochemical (*46*) data. Arp5/Ies6 has a key role in coupling ATP hydrolysis to sliding (*13–16*). Although a Arp5/Ies6 deletion mutant INO80 complex can hydrolyse ATP in a nucleosome stimulated manner, it is severely impaired in sliding nucleosomes but coupling of ATP hydrolysis to sliding is restored by titrating in purified Arp5/Ies6 (*15*). Mutation of key residues in Arp5 (*46*) and Ies6 (*16*) have reduced sliding activity. Although many studies of mutants of Arp6/Ies6 have been carried out, only our dimer model provides a mechanism for how these proteins couple sliding to ATP-dependent translocation.

The “backwards” sliding of the histone core during translocation (Step 2) implies a step size of approximately ten base pairs that is dictated by energetic considerations of preferred nucleosome positioning as the histone core slides backwards rather than strict step size imposed by the enzyme which only imposes the start point (**Fig. 6**). Single molecule studies discussed above (*40*) have revealed that, after the initial pause, nucleosome sliding takes place in large steps with a size of 8-12 base pairs as measured by calibrated FRET changes on nucleosomes labelled at the short (lagging) overhang and the H3 tail. These large steps might comprise multiple, rapid shorter steps that are not time resolved in the experiments (indeed that might even be expected), but the result is ordered, equal sized exit DNA steps of approximately 10bp total. By contrast, single molecule studies on ISWI, Chd1 and Snf2h show stochastic exit DNA step sizes of single or a few base pairs (*47, 48*). Furthermore, histone-DNA crosslinking studies that track DNA entering and exiting nucleosomes during sliding by yeast INO80 also show a periodicity of 9-12bp for both entry and exit sites that is coordinated (*21, 25, 46*), but for ISW2 this periodicity is absent and entry sliding steps of 1-2 base pairs is observed (*21*), consistent with the single molecule data. No monomer-based model has provided an explanation for how this regular, ∼10bp step periodicity might be achieved.

Evidence for the undertwisted domain comes from a variety of studies. Sliding is more dependent upon DNA sequence bound to H2A/H2B at the entry and exit sites rather than the DNA bound more centrally in the wrap around the H3/H4 histones (*25*). The opposite would be predicted for a motor located at SHL2. In our model, the distance between the lead motor at the entry site and the Arp5/Ies6 subunit contacts in ADP State 1 is ∼35bp and this region of DNA would become both bent and underwound as the lead motor rotates the nucleosome as the complex progresses towards ADP State 1 (**Fig. 6**). If a 36bp stiff section of DNA duplex is placed at the entry site, then INO80 activity is impaired and interactions with Arp5/Ies6 are disrupted (*25*). By contrast, sliding of these modified nucleosomes by ISW2 is only marginally affected (*25*). Similarly, replacement of short (10bp) sections of DNA between SHL4 and SHL9 with stiffer sections of DNA affect sliding, with the most dramatic effect at SHL6/7 (*24*). For a monomer, this is proposed to be due to DNA bending at the motor yet this should also be a problem for the stiff sections at SHL8/9 and SHL10/11 which should pass through the motor at later stages of sliding yet these show the same effect as one placed at SHL4/5. Our dimer model places SHL6/7 at the centre of the undertwisted domain right at the start of the sliding reaction. Significantly, the modified nucleosomes in both studies also showed increased futile cycling of ATP (*24, 25*), consistent with uncoupled ATP-dependent nucleosome rotation in our model. No explanation or mechanism for uncoupled ATPase activity is provided by current monomer models. Additionally, sliding is dramatically reduced when gaps or nicks are placed in this region but not within the rest of the wrap (*21*). In direct contrast, nicks in the entry site region do not perturb sliding by ISW2 (*21*). Notably, nicks have a marginal effect on other remodellers, wherever they are situated in the nucleosome, and gaps only prevent translocation when they encounter the motor (*49, 50*). Underwinding would be relaxed by either a nick or gap in the entry site DNA between the motor and the Arp5/Ies6 contacts, confirming the importance of this process in driving sliding by INO80. Monomer models do not account for this sensitivity to nicks or gaps in this region.

Finally, an additional feature of this mechanism is that it would be easy to reverse direction by swapping roles of the lead and lagging motor complexes, without requiring dissociation, allowing adjustment of nucleosome position in response to the actin module encountering obstacles such as other nucleosomes, or proteins such as transcription factors or DNA repair complexes. Such a mechanism may also be important in spacing nucleosomes (*8*). Back and forth nucleosome sliding without dissociation has been observed for INO80 in single molecule experiments (*40*). Notably, a 10bp sliding step in one direction is frequently followed by a reversal back to the original position, again suggesting a consistent rather than stochastic exit step size. Monomer models cannot account for this reversal without disassociation due to the polarity of the motor (*7*), but our dimer model simply requires swapping of the roles of each monomer. An important corollary, however, is that one of the dimers has to be inactivated or they would be working against one another. Again, our model provides a mechanism for that process.

Taken together, this wide body of biochemical data provides compelling evidence to support almost every aspect of our model while being inconsistent with other models for both monomeric INO80 and SHL2-based remodellers (see Discussion below).

## Discussion

The structures reveal a striking asymmetry to create a division of labour between the complexes, with one acting as the “lead” motor to translocate DNA while the other acts passively but instead has a role in sensing DNA ahead of the complex and regulating translocation by the lead motor after approximately one turn of DNA to give a second step size of ∼10bp, providing synergistic rather than antagonistic complementarity. This second step explains how Arp5/Ies6 (of the lagging motor) couples ATP hydrolysis to nucleosome sliding (*13–16*). Thus, both complexes cooperate to effect and regulate sliding by contributing to different aspects of the process.

Double-stranded DNA translocating motors, including chromatin remodellers, create regions of altered DNA superhelical twist as the DNA tracks under the motor (*51, 52*). There are currently two widely popularised alternative mechanisms for the sliding of nucleosomes – the “twist defect” and “bulge/loop propagation” models, both of which incorporate changes in superhelical twist but in different ways (reviewed in *4, 5*). Both models have data to support them but also have energetic and kinetic limitations, particularly for INO80 where the translocating motor is located at SHL7/8, separated from the nucleosome wrap by a spacer section of DNA, unlike other remodeller motors which are located at SHL2 within the wrap. DNA is not a rigid rod but is in fact a deformable double coil, more akin to a spring. Consequently, it can absorb structural stresses such as twist changes, kinks/bulges and stretches within a broadly duplex helical structure. The structure of a nucleosome creates major contact points around the DNA wrap that act as pinch points for translocation. Consequently, pushing DNA towards the wrap is unlikely to be passed on equally, and simultaneously, around all of the superhelical locations around the nucleosome but is more likely to be absorbed differently around the wrap. Similarly, trying to slide the DNA by pulling on one end likely to be at least partially accommodated by stretching the DNA locally. By sliding the histone core rather than the DNA, INO80 spreads the strain across all of the superhelical pinch points simultaneously thereby averaging out the stress at each location which minimises the activation energy (and kinetics) for sliding across these sites, allowing them to transition simultaneously.

A further energetic consequence of sliding of DNA across the surface of the nucleosome by any twisting mechanism is that for each turn of DNA that slides there is an increase in supercoiling behind the translocating motor and a decrease in supercoiling ahead of it. The mechanism of sliding that we propose creates a topological supercoiled domain with underwinding of DNA trapped on the entry side of the nucleosome between the lead motor and the histone core, which will be relieved as the histone core slides back along the DNA wrap. Thus, sliding directionality is coupled to the creation, and then relief, of the supercoiling as a part of the reaction. This directionality is further facilitated by the restoration of additional superhelical contacts at both the entry and exit arms of the DNA wrap to return to the contacts observed in a canonical nucleosome. Consequently, the model we present retains elements from both the twist defect and bulge/loop propagation models but overcomes the energetic and mechanical limitations of those mechanisms in regard to INO80. The twist defect is stored as a superhelical underwinding in the DNA in a bulge/loop outside of the DNA wrap. The propagation, however, is conducted in a ∼10bp step around the histone core as it rotates towards this bulge/loop, retwisting the DNA as it goes in a reversal of the twist defect and relieving the superhelical tension outside of the DNA wrap.

The model we propose meets and explains the energetic consequences of nucleosome sliding by two molecules of INO80 acting together. Published data also support and explain aspects of sliding that are unique to INO80 including the nucleosome rotation prior to sliding (*11, 12, 16, 25, 40*), regulation by H3 rather than H4 histone tails (*8, 11*), role of Arp5 in coupling ATPase to sliding (*11–16, 46*), different step size compared to other remodellers (*21, 25, 40, 46*), and reversibility of nucleosome sliding (*40*). Furthermore, the model we propose may also explain why INO80 binds at a different DNA location on the DNA outside of the nucleosome compared to canonical remodellers that bind within it at SHL2. Although INO80 has a role in defining the +1 nucleosome positioning at transcription start sites (*53*), it also has an established role in DNA repair (*7, 27, 54, 55*). An *ino80* gene knockout makes yeast sensitive to chemical DNA damaging agents (hydroxyurea & methylmethane sulphonate (MMS)) as well as UV and ionising radiation, linking INO80 to the repair of a wide variety of DNA damage (*7*). The consequence of the unique INO80 motor location is that, unlike other remodellers, the entry site DNA coming into the translocation motor is not a part of the DNA wrap and the wrapped DNA is slid off the nucleosome away from the motor. This would provide INO80 with a potential role in exposing DNA lesions detected within the wrap (presumably by other proteins) by sliding the nucleosome off the damage to expose the damage to the DNA repair machinery without the damage having to pass through the translocating motor. Some lesions, such as single-stranded gaps (although not nicks), can prevent translocation by remodellers that bind at SHL2 when they encounter the motor (*49, 50*), so might explain the involvement of INO80 in DNA double-strand break and ssDNA gap repair (*7, 27*). Consequently, INO80 could be recruited to slide nucleosomes if damage is detected within the wrap. A recent structure of a fragment of the remodeller ATRX bound to a nucleosome shows the motor domains bound at SHL6 (*56*) indicating that operating from this location is not unique to INO80, raising the possibility this this may be a new class of remodellers.

## Acknowledgements

We thank Diamond for access and support of the Cryo-EM facilities at the UK national electron bio-imaging centre (eBIC), funded by the Wellcome Trust, MRC and BBSRC, and the LonCEM facility, funded by the Wellcome Trust. We thank Nora Cronin for assistance with data collection at the LonCEM facility.

## Author contributions

Conceptualization: ASBJ, RA, XZ & DBW Methodology: ASBJ, BZ, EAM & MTS Investigation: ASBJ & BZ Funding acquisition: XZ & DBW Supervision: XZ & DBW Writing: DBW & XZ analysed the data and wrote the manuscript with input from all the authors.

## Data and materials availability

Electron density maps are deposited at the Electron Microscopy Database and protein coordinates are deposited at the Protein Databank: ADP.BeF complex (PDB 33EI & EMDB-59394), ADP State 1 (PDB 33EJ, EMDB-59395), ADP State 2.1 (PDB 33EM, EMDB-59398) and ADP State 2.2 (PDB 33EK and EMDB-59396).

## Materials and Methods

### Preparation of the INO80 complex and 65N25 nucleosome for cryo-EM experiments

The INO80 complex was prepared as previously described (*15*). For cryo-EM sample preparation, a 65N25 nucleosome was used (N refers to the 147-bp Widom 601 nucleosome core (*6*). The 65N25 DNA was prepared by ligating annealed oligos designed with AvaI or HinfI overhangs compatible with the AvaI-HinfI core sequence as previously described, followed by purification on a MonoQ column using a salt gradient consisting of buffer A (20mM Tris 7.5, 1mM EDTA, 250mM NaCl.) and buffer B (20mM Tris 7.5, 1mM EDTA, 2M NaCl) (*11, 30*). The nucleosome DNA reconstitution and histone octamer purification via DEAE column purification were performed previously described (*11, 30*).

Oligos used to prepare the 65N25 are as follows:

+65bp (AvaI overhang underlined): 5’- TCCGGTAACTATCGTCTTGAGTCCAACCCGGTAAGACACGACTTATCGCCACC 3’- AGGCCATTGATAGCAGAACTCAGGTTGGGCCATTCTGTGCTGAATAGCGGTGGGGCT/5Phos/ +25bp (HinfI overhang underlined): 5’- /5Phos/<u>ATT</u>GTCCAGGGCGGCCGCGGATGCATTAATGCAG 3’- CAGGTCCCGCCGGCGCCTACGTAATTACGTC 65N25 sequence with the 65bp and 25 bp overhangs underlined: <u>TCCGGTAACTATCGTCTTGAGTCCAACCCGGTAAGACACGACTTATCGCCACCCCGAGTACATGC</u>ACAGG ATGTATATATCTGACACGTGCCTGGAGACTAGGGAGTAATCCCCTTGGCGGTTAAAACGCGGGGGACAGC GCGTACGTGCGTTTAAGCGGTGCTAGAGCTGTCTACGACCAATTGAGCGGCCTCGGCACCGGGATTGTCC AG<u>GGCGGCCGCGGATGCATTAATGCAG</u>

### Preparation of INO80-nucleosome-ADP complexes and INO80-nucleosome-ADP•BeF_3_ for cryo-EM grid preparation

The INO80-nucleosome-ADP complex for cryo-EM experiments was prepared as described previously, except ADP, instead of ADP•BeF_3_ and 500 nM INO80 and 250 nM nucleosome was used. The INO80-nucleosome- ADP•BeF_3_ complex for cryo-EM experiments was prepared as described previously, except 500 nM INO80 and 250 nM nucleosome were used (*11*).

### Cryo-EM grid preparation

Grids for cryo-electron microscopy were first cleaned through multiple rounds of washing with water followed by ethyl-acetate as described previously (*58*). 4.0µl INO80-nucleosome-ADP sample was then blotted onto Quantifoil R2/2 gold grids before being flash-frozen in liquid ethane at liquid nitrogen temperature with a FEI Vitrobot Mark IV (waiting time 30s, blotting time 1s) at 4 µ°C and 100% humidity. INO80-nucleosome-ADP•BeF_3_ was blotted onto Quantifoil R2/1 gold grids before being flash-frozen in liquid ethane, using a similar approach as described for the INO80-nucleosome-ADP sample.

### Data collection

For the INO80-nucleosome-ADP sample, a set of 30,058 movies were collected on a Titan Krios microscope operated at 300-kV acceleration voltage. Images were recorded on a K3 Bioquatum direct electron detector at a magnification of 80,000x for a final pixel size of 1.08 Å/pixel with a defocus range ranging from -0.3 to -1.7 µm. For the INO80-nucleosome-ADP•BeF_3_ sample, two data sets were collected. For the first data collection, a set of 30,058 movies were collected on a Titan Krios microscope operated at 300-kV acceleration voltage. Images were recorded on K3 Bioquantum direct electron detector at a magnification of 80,000x for a final pixel size of 1.1 Å/pixel with a defocus range ranging from -0.5 to -1.7 µm. The total dose was 41e-A fractionated over 39 frames. For the second data collection, a set of 34,430 movies was collected on the same Titan Krios microscope, and using the same parameters as described for the first data collection. For the second data collection, a set of 34,970 movies were collected on a Titan Krios microscope, using the same parameters as described for the first data collection.

### Cryo-EM data processing

For all cryo-EM data collected, each individual movie frames were aligned using MotionCor2, as previously described (*58*). CTF parameters were estimated using CryoSPARC (*59*). Particle picking was performed in CryoSPARC using a template picking with 2D class projects from an initially generated INO80-dimer volume model using create templates in CryoSPARC. Global and local resolution estimates were based on gold-standard Fourier shell correlation (FSC = 0.143).

The cryo-EM processing workflow for the INO80(dimer)-nucleosome and INO80(monomer)-nucleosome with ADP•BeF_3_ volume is summarised in Supplementary Data Fig. S2. For the first collected dataset, 2D classification in CryoSPARC was conducted, selecting for 2D classes containing density of INO80 resulted in a working particle pool of 1,298,934 particles. These were sub-divided into nine classes via heterogenous refinement in CryoSPARC, resulting in nine classes. For the particles that were indexed in the INO80(dimer)-nucleosome, particles in class #1 (55,652 particles) and class #5 (28,689 particles) were selected and merged before subjected to 2D classification in CryoSPARC, resulting in a working pool of 58,318 particles. These particles were then subjected to heterogenous refinement in CryoSPARC to split them into 3 separate classes. Particles indexed in class #1.1 (33,852) were selected for further processing, where they were imported into RELION (*60*) for 3D refinement without a mask. The RELION refined particles were then subjected to one round of 3D classification without alignment with a soft mask around the lagging SC2 (INO80 complex minus A-module). This generated two classes, with class #1.1.2 (18,498 particles) being selected for further processing, which consisted of one round of 3D Refinement in RELION, before being subsequently merged with INO80(dimer)-nucleosome particles in the second collected dataset (processed in a similar pathway).

For the second collected dataset, 2D classification in CryoSPARC resulted in a working pool of 1,401,976 particles. These were sub-divided into nine classes via heterogenous refinement in CryoSPARC, resulting in nine classes. For the particles that were indexed in a INO80(dimer)-nucleosome class #1 (65,789 particles) were selected for further processing, which involved one round of heterogenous refinement in CryoSPARC to split the particles into three separate classes. The particles indexed into class #1.1 (41,869 particles) and class #1.2 (8,696 particles) were selected for further processing where they were merged and subjected to 2D classification resulting in a working pool of 48,899 particles. These particles were then imported into RELION where they were subjected to one round of 3D refinement without a mask, before being further split into two classes via RELION 3D classification without alignment (T=20). Particles indexed into class #1.1.2 (33,111) were selected and subjected to 3D refinement in RELION, before being subsequently merged with the INO80(dimer)-nucleosome particles processed in the first collected dataset. The merged INO80(dimer)-nucleosome was then subjected to RELION 3D refinement, before being subjected to focused masked refinements in RELION. These focused refinements consisted of 7 separate soft masks over: 1) the leading RVBL1/RVBL2 hexamer, leading IES2 (res. 271-342) and leading INO80 (Insert domain). and leading ARP5/IES6, 2) the leading A-module (SC1), 3) the leading RVBL1/RVBL2 hexamer, leading IES2 (res. 271-342), leading INO80 (Insert domain), INO80 (HD1:HD2) and nucleosomal DNA, 4) nucleosome, 5) the lagging RVBL1/RVBL2 hexamer, lagging IES2 (res. 217-257 and res. 271-342), lagging INO80 (Insert domain), INO80 (HD1:HD2) and nucleosomal DNA, 6) the lagging RVBL1/RVBL2 hexamer and lagging ARP5/IES6, and 7) the lagging SC1 with nucleosome DNA overhangs.

For the particles indexed in the INO80(monomer)-nucleosome- ADP•BeF3 class (Supplementary Data Fig. S2), in the first collected dataset, particles in class #8 (118,770) were subjected to one round of homogenous refinement in CryoSPARC, while in the second collected dataset, particles in class #8 (77,533 particles) were subjected to one round of homogenous refinement in CryoSPARC before being subsequently merged with the INO80(monomer)-nucleosome particles in the first collected dataset. The merged particles were then subjected to 2D classification in CryoSPARC, resulting in a working pool of 165,730 particles. These particles were then further split into 3 separate classes via 3D classification in CryoSPARC, particles in class #8.4, an ‘open’ motor class (32,075 particles) and class #8.6, a ‘closed’ motor class (47,868 particles) were selected and kept separate from each other for further processing.

The cryo-EM processing workflow for the INO80(dimer)-nucleosome and INO80(monomer)-nucleosome in the presence of ADP is summarised in Supplementary Data Fig. S3. Briefly, multiple rounds of 2D classification were conducted in CryoSPARC resulting in a working pool of 1,245,441 particles. These were further sorted by heterogenous refinement in CryoSPARC which resulting in three initial classes, class #1.1 INO80(dimer)-nucleosome, class #1.2 INO80(monomer)-nucleosome and class #1.3 INO80-apo class. For the subset of particles that were indexed into the INO80(dimer)-nucleosome-ADP (class #1 [411,202 particles]), a second round of heterogenous refinement was performed to further split the particles into a subset of three initial states which consisted of class #1.1 (State 1 - 143,618 particles), class #1.2 (138,909 particles) and class #1.3 (128,675 particles). Particles in State 1 were subsequently refined in CryoSPARC local refinement with a mask over 1) lead SC2 INO80 complex (INO80 complex minus the A-module (SC1)), 2) lagging SC2 INO80 complex, 3) nucleosome, 4) lead A-module (SC1) and 5) lagging SC1, to generate five separate focused refined volumes. The particles in class #1.2 (138,909) were imported into RELION and were subjected to one round of 3D classification without alignment (T=40) into two separate classes, class #1.2.1 (State 2.1 - 74,172 particles) and class #1.2.2 (State 2.2 - 64,737 particles) with a soft mask over the lead ARP5/IES6, leading INO80 (HD1:HD2), nucleosome, lagging ARP5/IES6 and lagging INO80(HD1:HD2). For particles in State 2.1, the particles were refined in RELION using a mask over: 1) leading RVBL1/RVBL2, ARP5/IES6 and HD2, 2) lagging RVBL1/RVBL2, ARP5/IES6, and HD2 3) nucleosome, lead HD1, lagging HD2, 4) lead A-module (SC1), 5) lagging SC1, to generate five separate focused refined volumes. For particles in State 2.2, the particles were refined in RELION using a mask over: 1) leading RVBL1/RVBL2, ARP5/IES6 and HD2, 2) lagging RVBL1/RVBL2, ARP5/IES6, and HD2 3) nucleosome, lead HD1, lagging HD2, 4) lead SC1, 5) lagging SC1, to generate five separate focused refined volumes. For particles indexed into class #1.3, the particles were locally refined in CryoSPARC using a mask over 1) leading SC2, 2) leading SC1, 3) nucleosome, 4) lagging SC2 and 5) lagging SC1, to generate five separate focused refined volumes.

For the subset of particles that were indexed into the INO80(monomer)-nucleosome-ADP (class #2), the particles were sub-divided into three classes using CryoSPARC 3D refinement with a mask over the nucleosome and INO80 (HD1:HD2) domains, resulting in class #2.1 (72,327 particles), class #2.2 (84,059 particles) and class #2.3 (95,444 particles). The particles in class #2.3 were then subjected to two rounds of local refinement in CryoSPARC, whereby in the first round of refinement a soft mask over the nucleosome and INO80 (HD1:HD2) domains was used, generating a local refined volume consisting of the nucleosome and INO80 (HD1:HD2) domains. A second round of refinement was then conducted on the locally refined nucleosome and INO80 (HD1:HD2) domains volume using a soft mask over the INO80 (HD1:HD2) domains, to generate a focused refined volume of the INO80 (HD1:HD2) domains. To generate the locally refined volume of SC1 bound to both overhangs, the particles in class #2.3 were subjected to one round of local refinement in CryoSPARC using a soft mask over SC1 and the nucleosome overhangs.

### Model building and refinement

In the cryo-EM volume for the INO80-nucleosome with ADP in State 1, for the focused refined volume consisting of the leading SC2 complex in State 1. The built-in coordinates for the lead RVBL1/RVBL2 hexamer, ARP5/IES6, INO80 (insert), INO80 (HD1:HD2) was docked into the focused refined volume using the 3.2Å INO80-nucleosome complex (PDB: 7ZI4) as an initial model. Manual changes were subsequently made in COOT (*61*) to manually fit the coordinates within the focused refined the volume. For the focused refined volume consisting of the lagging SC2 complex in State 1. The lead RVBL1/RVBL2 hexamer, ARP5/IES6, INO80 (insert), INO80 (HD1:HD2) was docked into the focused refined volume using the 3.2Å INO80-nucleosome complex (PDB: 7ZI4) as an initial model. Manual changes were subsequently made in COOT to manually fit the coordinates within the focused refined the volume. For the focused refined volume consisting of the nucleosome in State 1. The nucleosome from the INO80-nucleosome complex (PDB: 7ZI4) was docked into the focused refined volume. Manual changes were subsequently made in COOT to manually fit each of the coordinates into the volume. For the focused refined volume consisting of the leading SC1 in State 1. (AlphaFold (*62*) was used to generate an initial model of the SC1 complex. Manual changes were subsequently made in Chimera (*63*) and COOT to manually fit each model into the volume. For the focused refined volume consisting of the lagging SC1 in State 1. AlphaFold was used to generate an initial model of the SC1 complex. Manual changes were subsequently made in COOT to manually fit each model into the volume.

In the cryo-EM volume for the INO80-nucleosome with ADP in State 2.2, for the INO80(dimer)-nucleosome complex with ADP in State 2.2, in the focused refined volume consisting of the lead RVBL1/RVBL2 hexamer, ARP5/IES6, INO80 (insert), INO80 HD2, INO80 (C-ter). The built-in coordinates for the RVBL1/RVBL2 hexamer and INO80 (insert) from the INO80-nucleosome complex (PDB: 7ZI4) was docked into the volume in Chimera, before being manually built in COOT. The ARP5/IES6 from the INO80-nucleosome complex (PDB: 7ZI4) was then docked into the volume, with the ADP•BeF3 being omitted and replaced with ADP. For the focused refined volume of leading SC1, AlphaFold was used to generate an initial coordinate of the leading SC1, the regions that were poorly predicted and poorly fitted were omitted in COOT. Each individual component of the SC1 (ARP4, ARP8, Actin and INO80 [res. 269-374]) was then docked in separately into the focused refined volume, using Chimera, and manually built in COOT. For the focused refined volume of the lagging SC1, AlphaFold was used to generate an initial coordinate of the leading SC1, the regions that were poorly predicted and poorly fitted were omitted in COOT. Each individual component of the SC1 (ARP4, ARP8, Actin and INO80 [res. 269-374]) was then docked in separately into the focused refined volume, using Chimera, and manually built in COOT. For the INO80(dimer)-nucleosome complex with ADP in State 2.2, in the focused refined volume consisting of the leading RVBL1/RVBL2 hexamer, leading ARP5/IES6, leading INO80 (insert), leading INO80 HD2. The built-in coordinates for the RVBL1/RVBL2 hexamer and INO80 (insert) from the INO80-nucleosome complex (PDB: 7ZI4) was docked into the volume in Chimera, before being manually built in COOT. The ARP5/IES6 from the INO80-nucleosome complex (PDB: 7ZI4) was then docked into the volume, with the ADP•BeF3 being omitted and replaced with ADP.

In the cryo-EM volume for the INO80-nucleosome with ADP in State 2.1, for the INO80(dimer)-nucleosome complex with ADP in State 2.1, in the focused refined volume consisting of the lagging RVBL1/RVBL2 hexamer, lagging ARP5/IES6, lagging INO80 (insert), lagging INO80 HD2. The built-in coordinates for the RVBL1/RVBL2 hexamer and INO80(insert) from the INO80-nucleosome complex (PDB: 7ZI4) were docked into the volume in Chimera, before being manually built in COOT. The ARP5/IES6 from the INO80-nucleosome complex (PDB: 7ZI4) was then docked into the volume, with the ADP•BeF3 being omitted and replaced with ADP. For the INO80(dimer)-nucleosome complex with ADP in State 2.1 in the focused refined volume consisting of the nucleosome and the leading and lagging INO80 (HD1). The built-in-coordinates for the nucleosome from the INO80-nucleosome complex (PDB: 7ZI4) was docked into the volume in Chimera, before manual adjustments in COOT. The leading INO80 (HD1) from the was then docked in INO80-nucleosome complex (PDB: 7ZI4) to the volume in Chimera, before manual adjustments in COOT. The lagging INO80 (HD1) from the was then docked in INO80-nucleosome complex (PDB: 7ZI4) to the volume in Chimera, before manual adjustments in COOT. For the focused refined volume of leading SC1, AlphaFold was used to generate an initial coordinate of the leading SC1, the regions that were poorly predicted and poorly fitted were omitted in COOT. Each individual component of the SC1 (ARP4, ARP8, Actin and INO80 [res. 269-374]) was then docked in separately into the focused refined volume, using Chimera, and manually built in COOT. For the focused refined volume of the lagging SC1, AlphaFold was used to generate an initial coordinate of the leading SC1, the regions that were poorly predicted and poorly fitted were omitted in COOT. Each individual component of the SC1 (ARP4, ARP8, Actin and INO80 [res. 269-374]) was then docked in separately into the focused refined volume, using Chimera, and manually built in COOT.

In the cryo-EM volume for the INO80-nucleosome with ADP in class #1.3, for the focused refined volume consisting of the leading SC2 complex in class #1.3. The built-in coordinates for the lead RVBL1/RVBL2 hexamer, ARP5/IES6, INO80 (insert), INO80 (HD1:HD2) was docked into the focused refined volume using the 3.2Å INO80-nucleosome complex (PDB: 7ZI4) as an initial model. Manual changes were subsequently made in COOT to manually fit the coordinates within the focused refined the volume. For the focused refined volume consisting of the lagging SC2 complex in class #1.3. The lead RVBL1/RVBL2 hexamer, ARP5/IES6, INO80 (insert), INO80 (HD1:HD2) was docked into the focused refined volume using the 3.2Å INO80-nucleosome complex (PDB: 7ZI4) as an initial model. Manual changes were subsequently made in COOT to manually fit the coordinates within the focused refined the volume. For the focused refined volume consisting of the nucleosome in State 1. The nucleosome from the INO80-nucleosome complex (PDB: 7ZI4) was docked into the focused refined volume. Manual changes were subsequently made in COOT to manually fit each model into the volume. For the focused refined volume consisting of the leading SC1 in class #1.3. AlphaFold was used to generate an initial model of the SC1 complex. Manual changes were subsequently made in COOT to manually fit each atomic models into the volume. For the focused refined volume consisting of the lagging A-module (SC1) in class #1.3. AlphaFold was used to generate an initial model of the SC1 complex. Manual changes were subsequently made in COOT to manually fir the coordinates into the volume.

For the INO80(monomer)-nucleosome-ADP coordinates, in the focused refined volume of the nucleosome and INO80 (HD1:HD2), the built-in coordinates of the INO80 (HD1:HD2) from the INO80-nucleosome complex (PDB: 7ZI4) was docked into the focused refined volume in Chimera, before manual adjustments were made in COOT. The nucleosome from the INO80-nucleosome complex was (PDB: 7ZI4) was then docked into the focused refined volume in Chimera, before manual adjustments were made in COOT. For the focused refined volume of the INO80 (HD1:HD2), the built-in coordinates of the INO80 (HD1:HD2) from the INO80-nucleosome complex (PDB: 7Z14) was docked into the focused refined volume in Chimera, before manual adjustments were made in COOT. For the focused refined volume of SC1 bound to both nucleosome overhangs, AlphaFold was used to generate an initial model of SC1 and the DNA was generated in Chimera. Manual changes were subsequently made in Chimera and COOT to manually fit the coordinates into the volume.

In the model building for the in the INO80(dimer)-nucleosome-ADP•BeF3 focused refined volumes, for the INO80(dimer)-nucleosome complex with ADP•BeF3, for the focused refined volume of the leading RVBL1/RVBL2 hexamer, INO80 insert domain, IES2 (res. 271-342) and leading ARP5/IES6. The built-in coordinates for the RVBL1/RVBL2 hexamer, IES2 (res. 271-342) INO80 insert domain, ARP5/IES6 from the 3.2Å INO80-nucleosome structure (PDB: 7ZI4) was docked into focused refined volume in Chimera before manual adjustments were then done in COOT. For the focused refined volume of the leading RVBL1/RVBL2 hexamer, leading IES2 (res. 271-342), leading INO80 (Insert domain), INO80 (HD1:HD2) and nucleosomal DNA, the built-in coordinates for the INO80 (HD1:HD2)-nucleosome from 3.2Å INO80-nucleosome structure (PDB: 7ZI4) was docked into focused refined volume in Chimera before manual adjustments were then done in COOT. For the nucleosome, the built-in coordinates for the nucleosome from 3.2Å INO80-nucleosome structure (PDB: 7ZI4) was docked into focused refined volume in Chimera before manual adjustments were then done in COOT. For the focused refined volume of the leading SC1, AlphaFold was used to generate an initial model of the SC1 complex, which was docked into the focused refined volume of the SC1 complex. Manual adjustments were then done in COOT.

For the focused refined volume of the lagging RVBL1/RVBL2 hexamer, leading IES2 (res. 271-342), lagging INO80 (Insert domain), INO80 (HD1:HD2) and nucleosomal DNA, the built-in coordinates for the INO80 (HD1:HD2)-nucleosome from 3.2Å INO80-nucleosome structure (PDB: 7ZI4) was docked into focused refined volume in Chimera before manual adjustments were then done in COOT. For the nucleosomal DNA, the built-in coordinates for the nucleosomal DNA from 3.2Å INO80-nucleosome structure (PDB: 7ZI4) was docked into focused refined volume in Chimera before manual adjustments were then done in COOT. The built-in coordinates for the lagging RVBL1/RVBL2 hexamer, lagging IES2 (res. 271-342), leading INO80 (Insert domain) from 3.2Å INO80-nucleosome structure (PDB: 7ZI4) was docked into focused refined volume in Chimera before manual adjustments were then done in COOT. For the IES2 (res. 217-257), AlphaFold was used to predict the IES2 structure, the predicted coordinates for IES2 (res. 217-257) were then docked into the focused refined volume before manual adjustments were done in COOT.

For the INO80(dimer)-nucleosome complex with ADP•BeF3, for the focused refined volume of the lagging RVBL1/RVBL2 hexamer, INO80 insert domain, IES2 (res. 271-342) and leading ARP5/IES6. The built-in coordinates for the RVBL1/RVBL2 hexamer, IES2 (res. 271-342) INO80 insert domain, ARP5/IES6 from the 3.2Å INO80-nucleosome structure (PDB: 7ZI4) was docked into focused refined volume in Chimera before manual adjustments were then done in COOT. For the focused refined volume of the leading SC1, AlphaFold was used to generate an initial model of the SC1 complex, which was docked into the focused refined volume of the SC1 complex. Manual adjustments were then done in COOT. For the focused refined volume of the nucleosome, the nucleosome, the built-in coordinates for the nucleosome from 3.2Å INO80-nucleosome structure (PDB: 7ZI4) was docked into focused refined volume in Chimera before manual adjustments were then done in COOT.

For the INO80(monomer)-nucleosome complex with ADP•BeF3, In the ‘open’ motor volume, the built-in coordinates of the INO80-nucleosome complex (PDB:7ZI4) was docked into the volume using Chimera before manual adjustments were done in Chimera and COOT. In the ‘closed’ motor volume was docked into the volume using Chimera before manual adjustments were done in Chimera and COOT.

**Supplementary Fig. S1.**
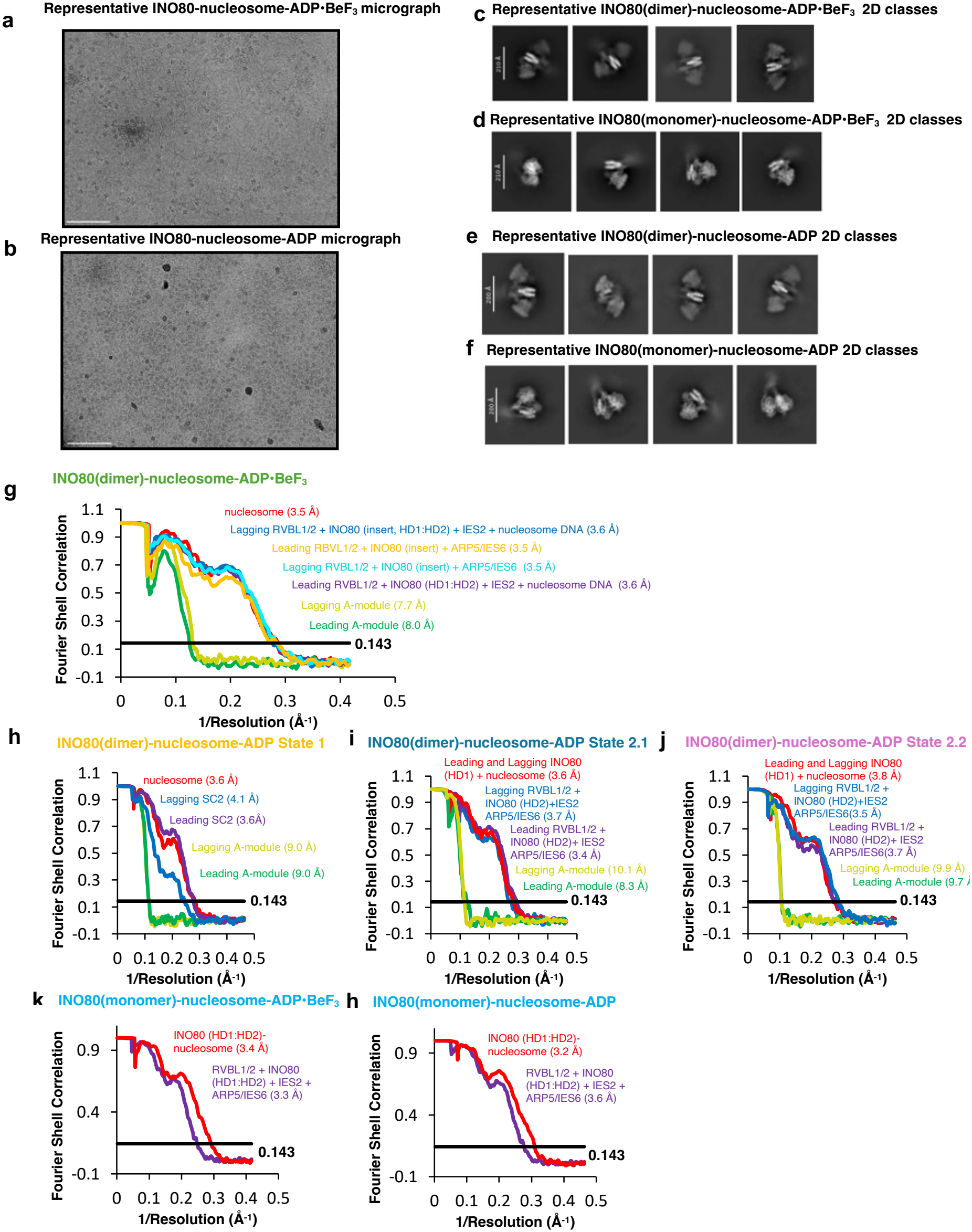
CryoEM micrographs, 2D classes and resolution of reconstructions. **a-b,** representative micrographs of ADP.BeF3 and ADP datasets. **c-f,** 2D classes of the two datasets showing a single nucleosome with either one (monomer) or two (dimer) INO80 bound. **g-h**, FSC curves and resolution at FSC=0.143 of the different reconstructions and local regions after focused refinements.

**Supplementary Fig. S2.**
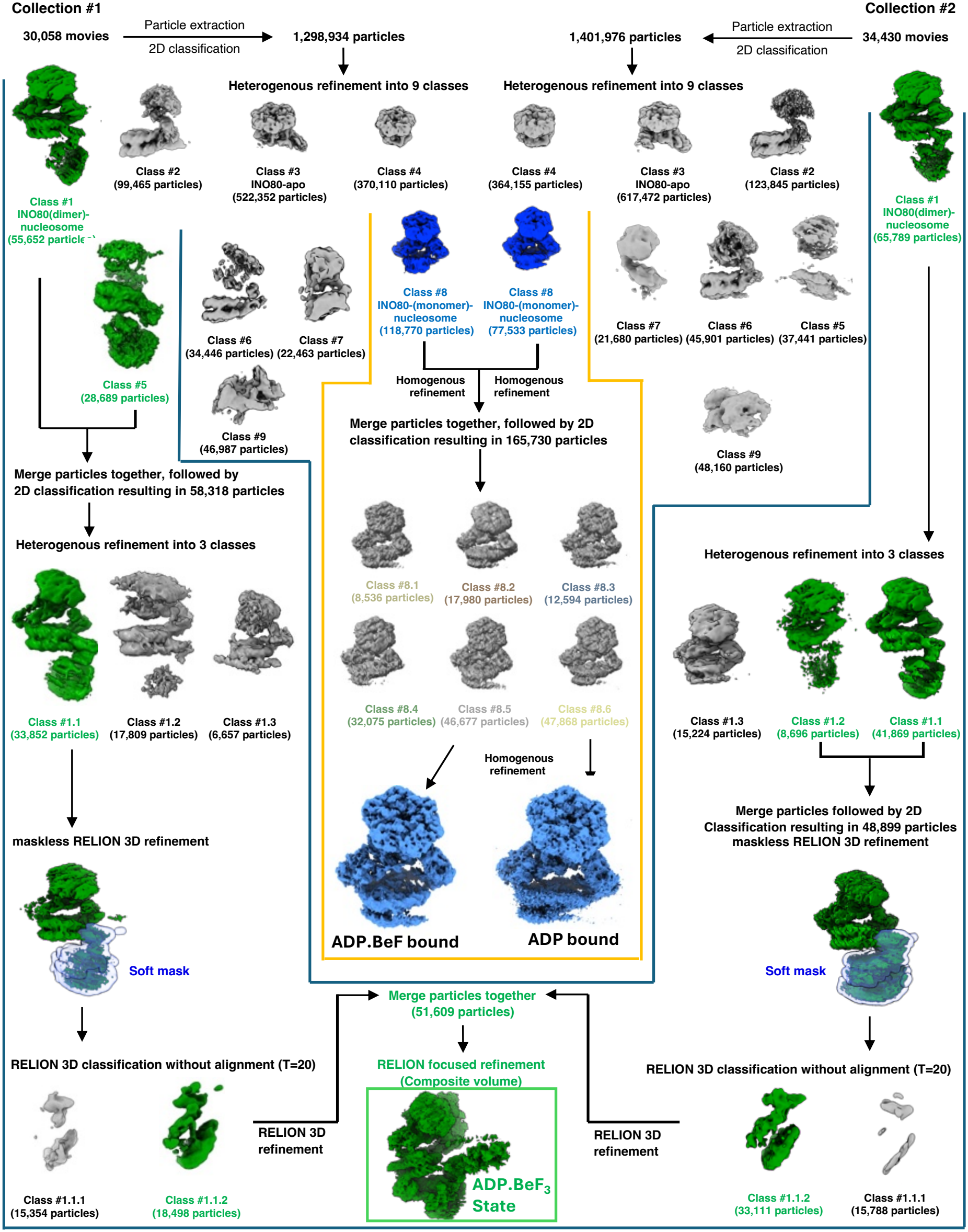
Cryo-EM processing workflow for the INO80-Nucleosome in the presence of ADP•BeF_3_ dataset. Boxed is the final reconstruction.

**Supplementary Fig. S3.**
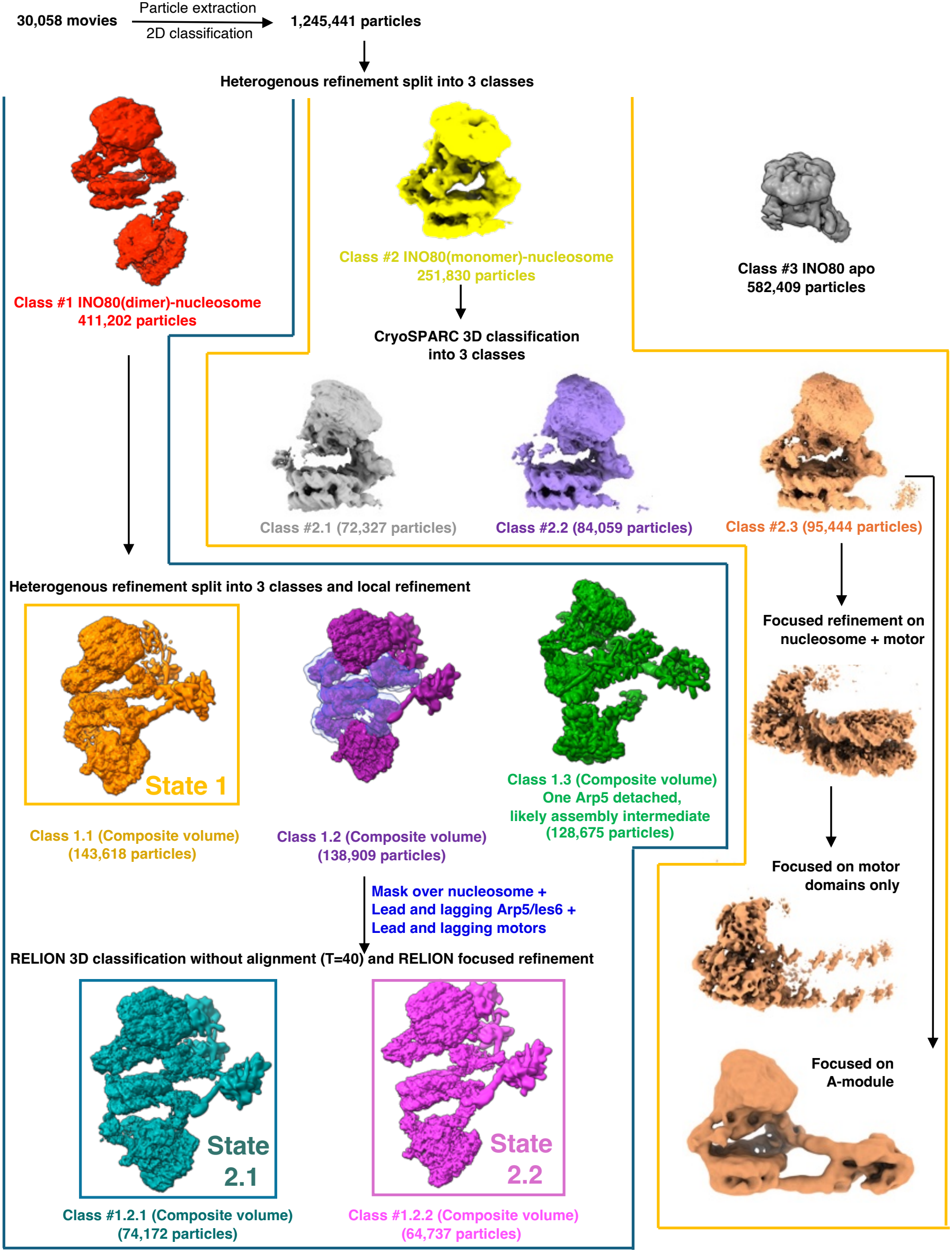
Cryo-EM processing workflow for the INO80-nucleosome in complex with ADP dataset. Boxed are the final reconstructions for the three ADP States described in the text.

**Supplementary Fig. S4.**
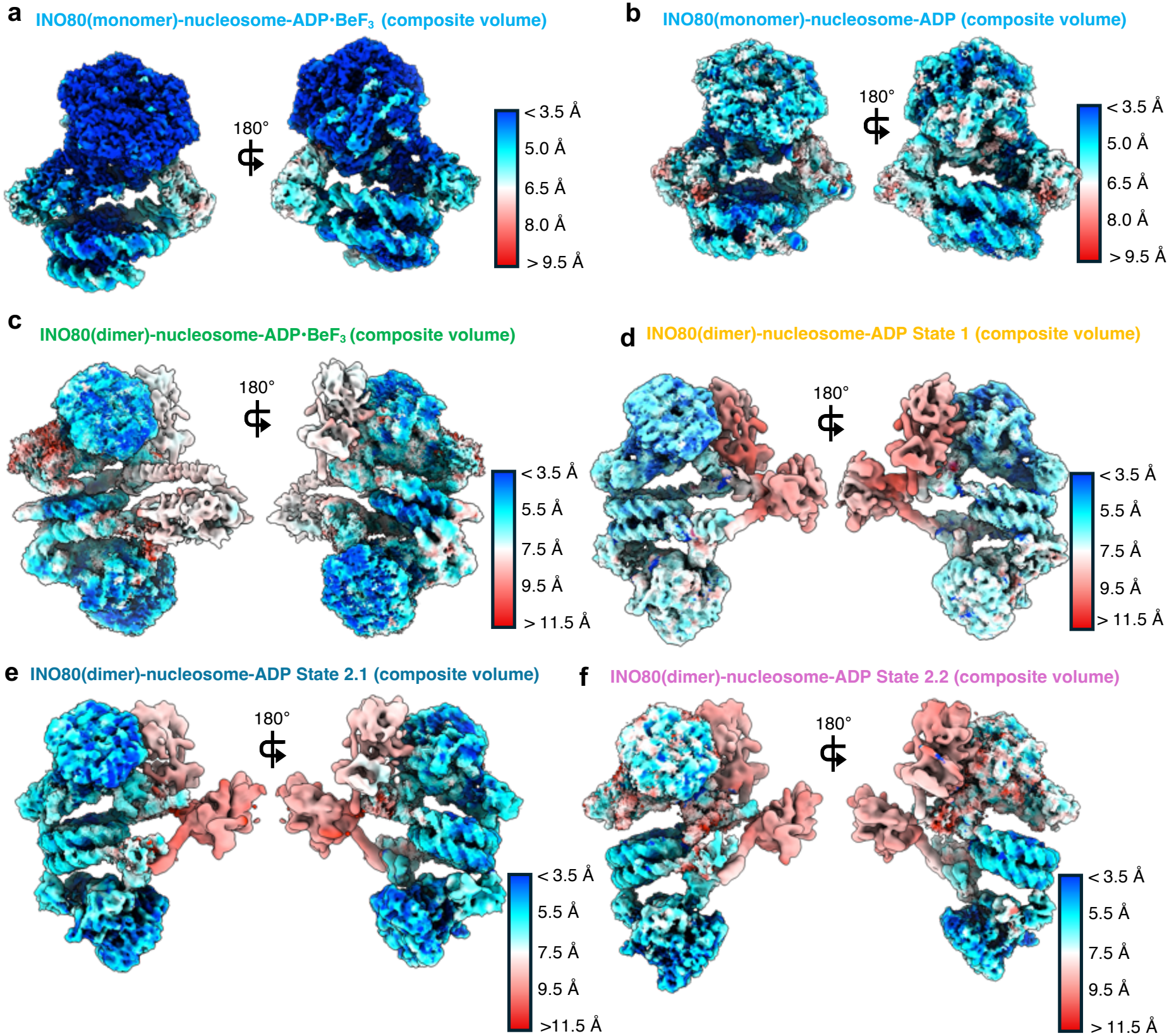
Quality of cryo-EM volumes in the INO80-nucleosome-ADP and nucleosome-ADP•BeF_3_. Local resolution map of the INO80 monomer-nucleosome in (a) ADP•BeF_3,_, and (b) ADP. Local resolution maps of composite volumes of (c) INO80(dimer)-nucleosome-ADP•BeF_3_, (d) INO80(dimer)-nucleosome-ADP State 1, (e) INO80(dimer)-nucleosome-ADP State 2.1, and (f) INO80(dimer)-nucleosome-ADP State 2.2.

**Supplementary Fig. S5.**
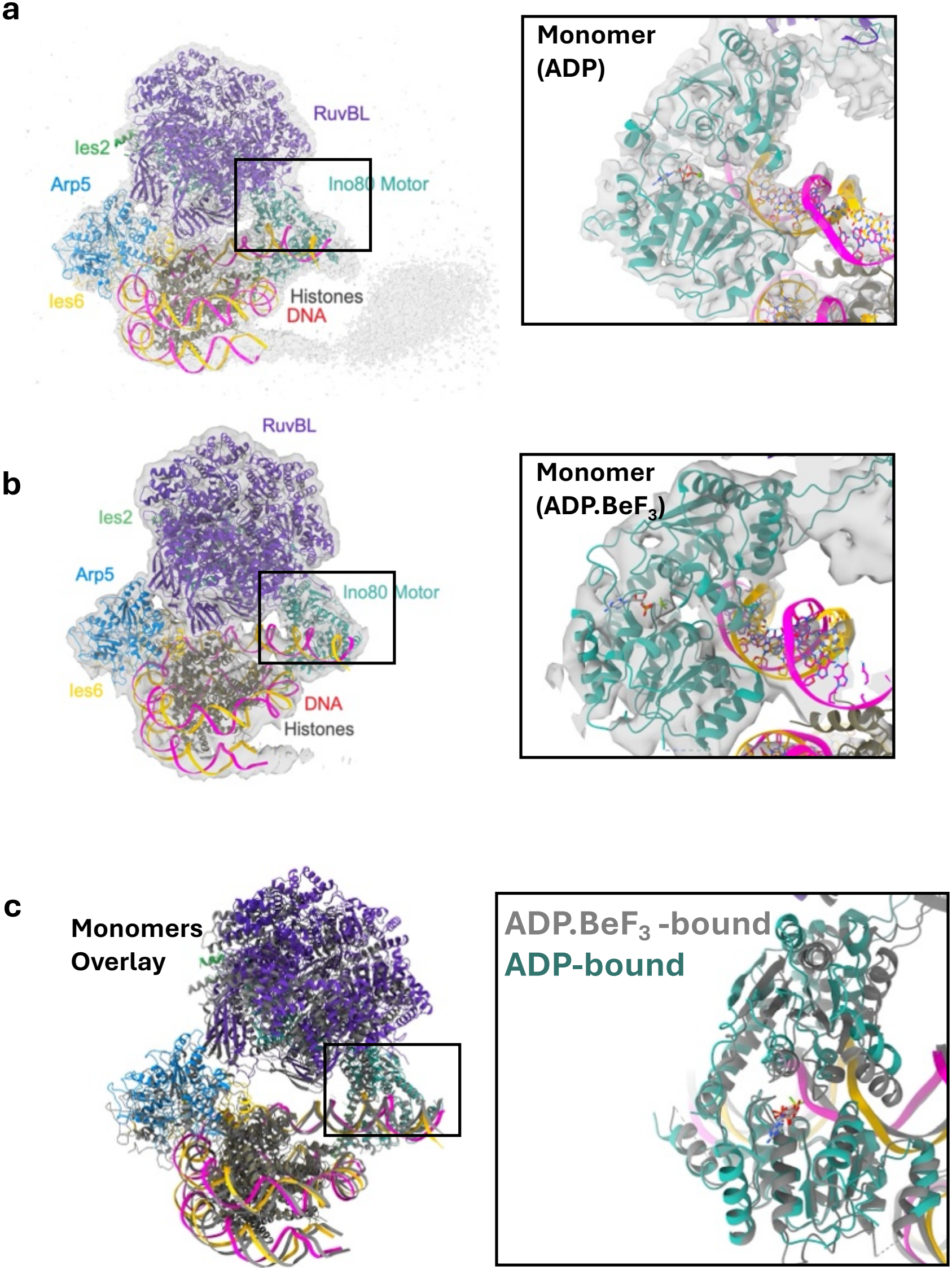
Reconstructions of monomeric INO80 in complex with nucleosome. 3D reconstructions and models fitted in, with boxed zoomed in view around motor domains for (a) ADP monomer, (b) ADPBeF3 monomer, and (c) overlay of the two states on one of the motor domains showing motor domain is more open in the ADP bound structure.

**Supplementary Fig. S6.**
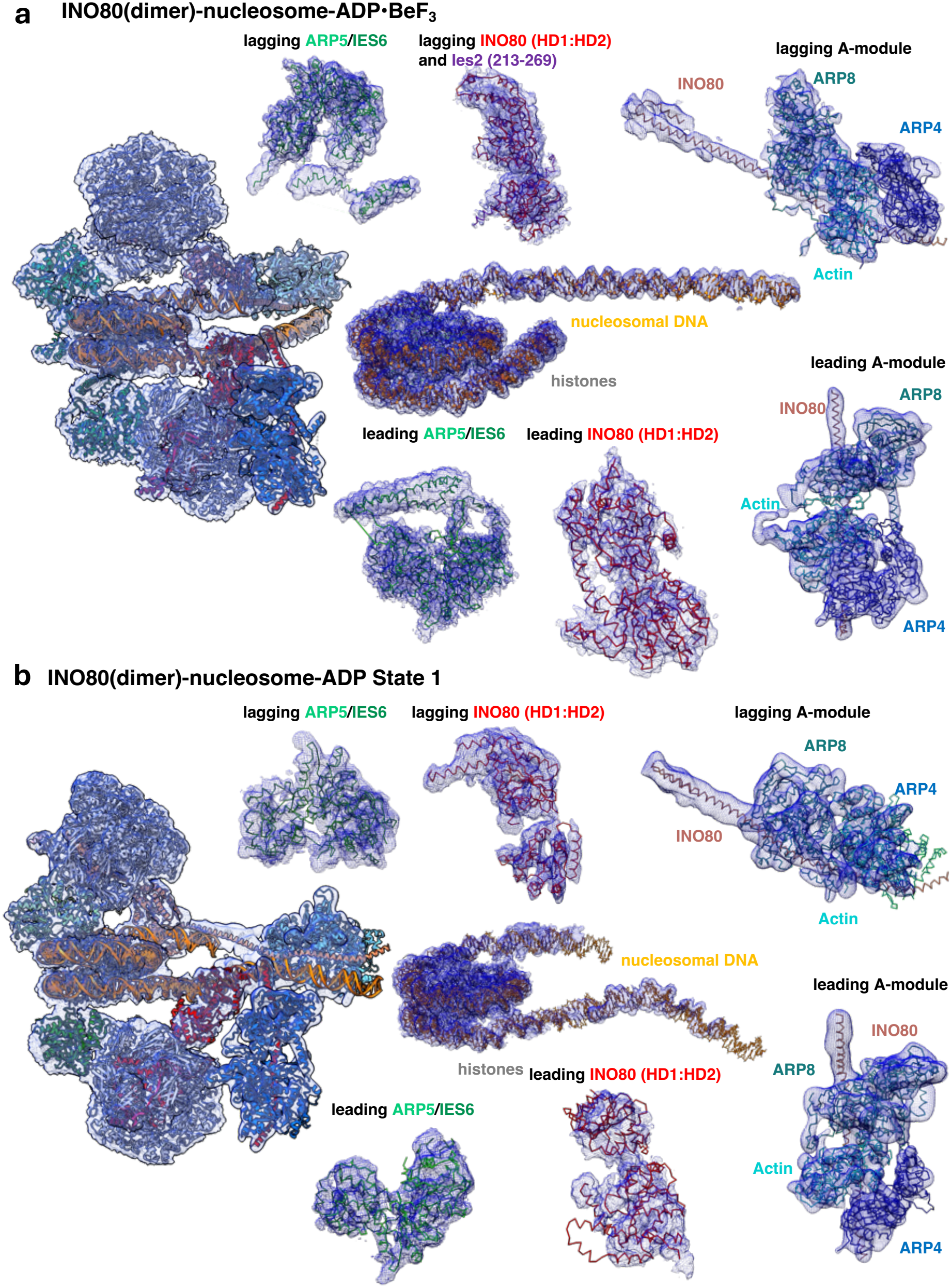
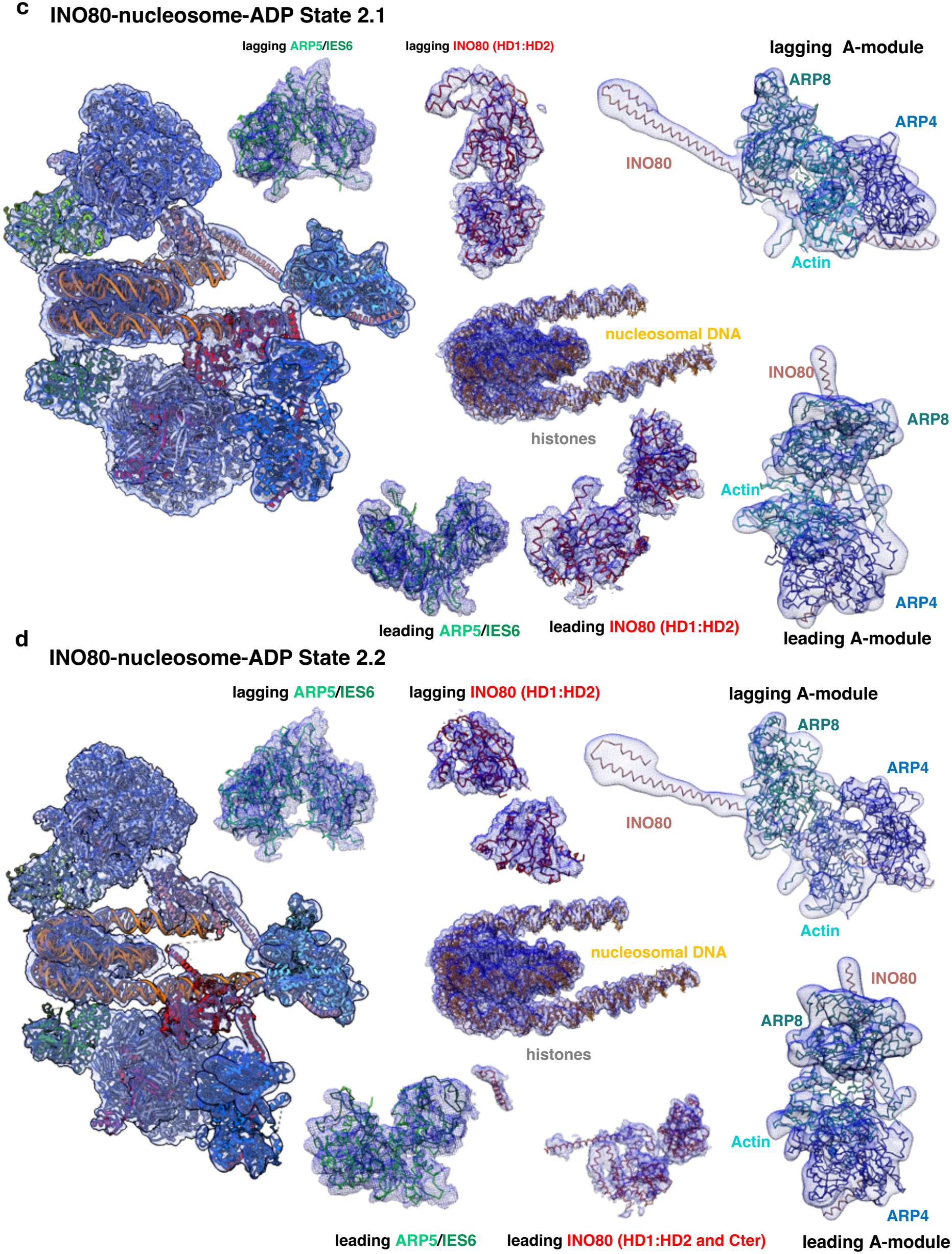
Representative density for the focused refined volumes (a) INO80-nucleosome-ADP.BeF_3_ , (b) ADP State 1, (continues over page).

**Supplementary Fig. S7.**
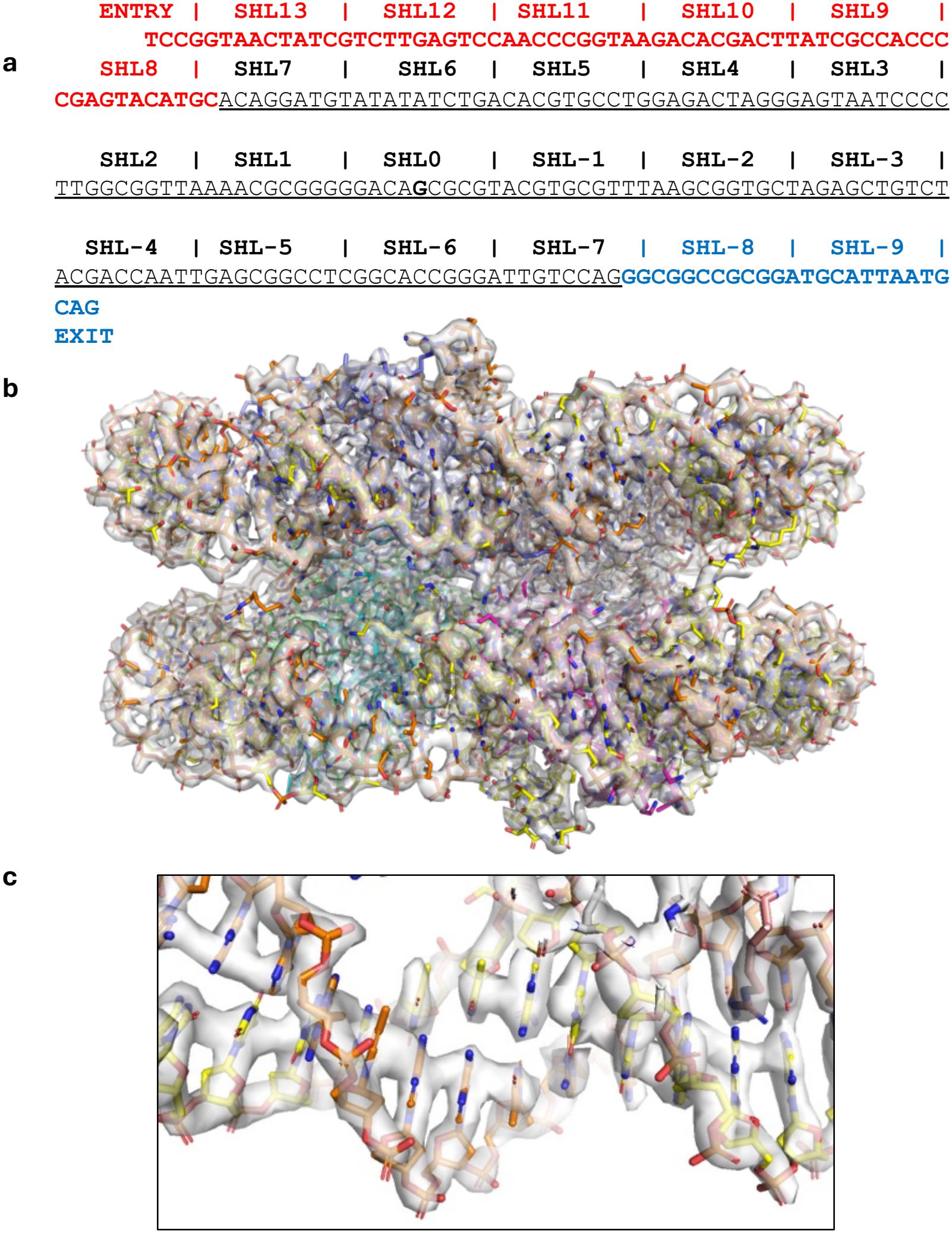
Nucleosome used in this study. a) Sequence of the 65N25 nucleosome. The 65bp overhang is in red, the 25bp overhang in blue and the Widom 601 sequence (147bp) is underlined, with the dyad G residue in bold. Superhelical locations (SHL) and entry & exit are marked for reference, as used in the text. b) The quality of the map allowed confirmation of DNA register to ensure correct location at the histone dyad. c) Zoom in of a short section of DNA wrap.

**Supplementary Fig. S8.**
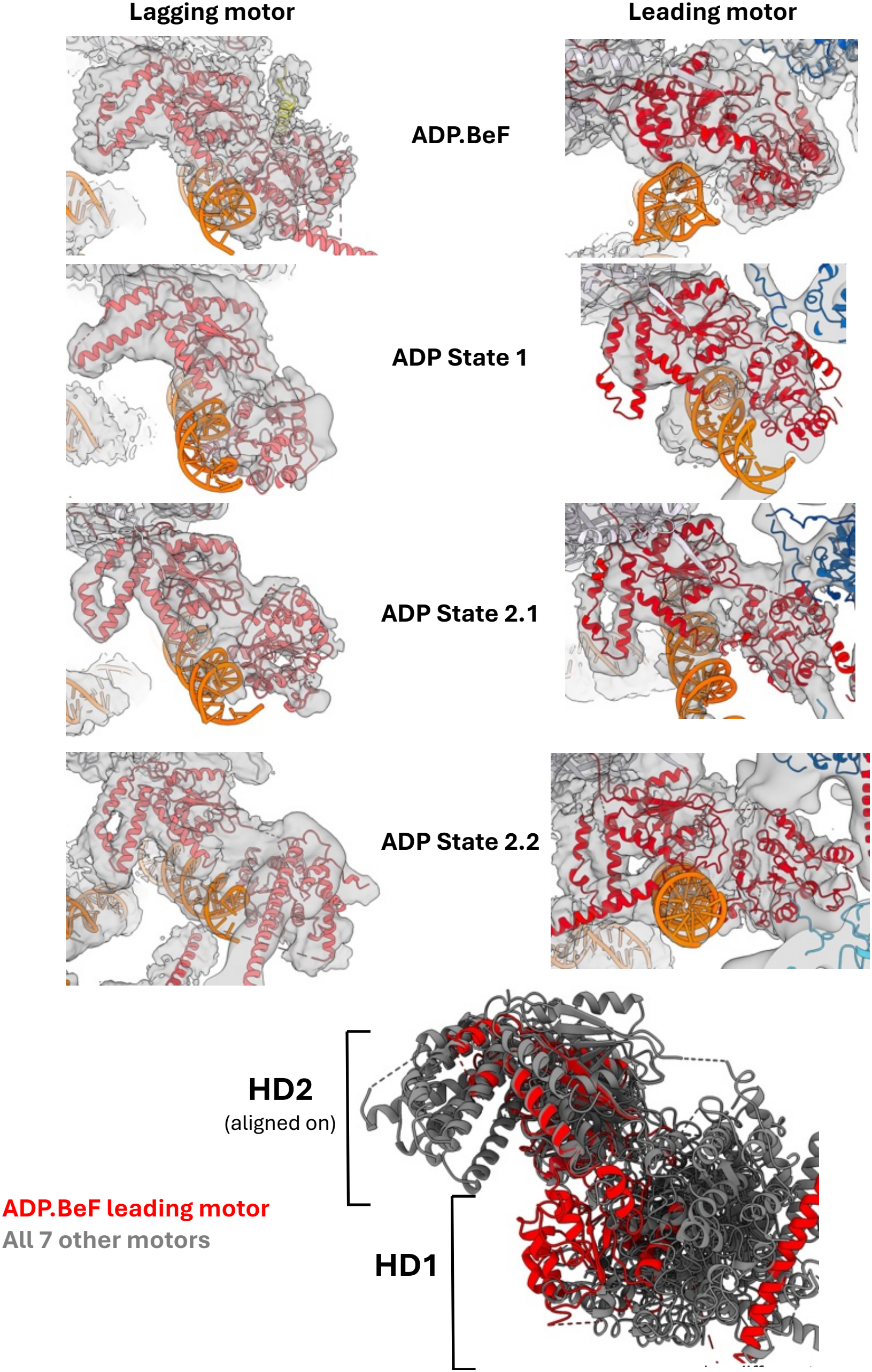
Structural comparison of motor domains in the different reconstructions. Only lead motor in the ADP.BeF is in the conformation that is competent for

**Supplementary Fig. S9.**
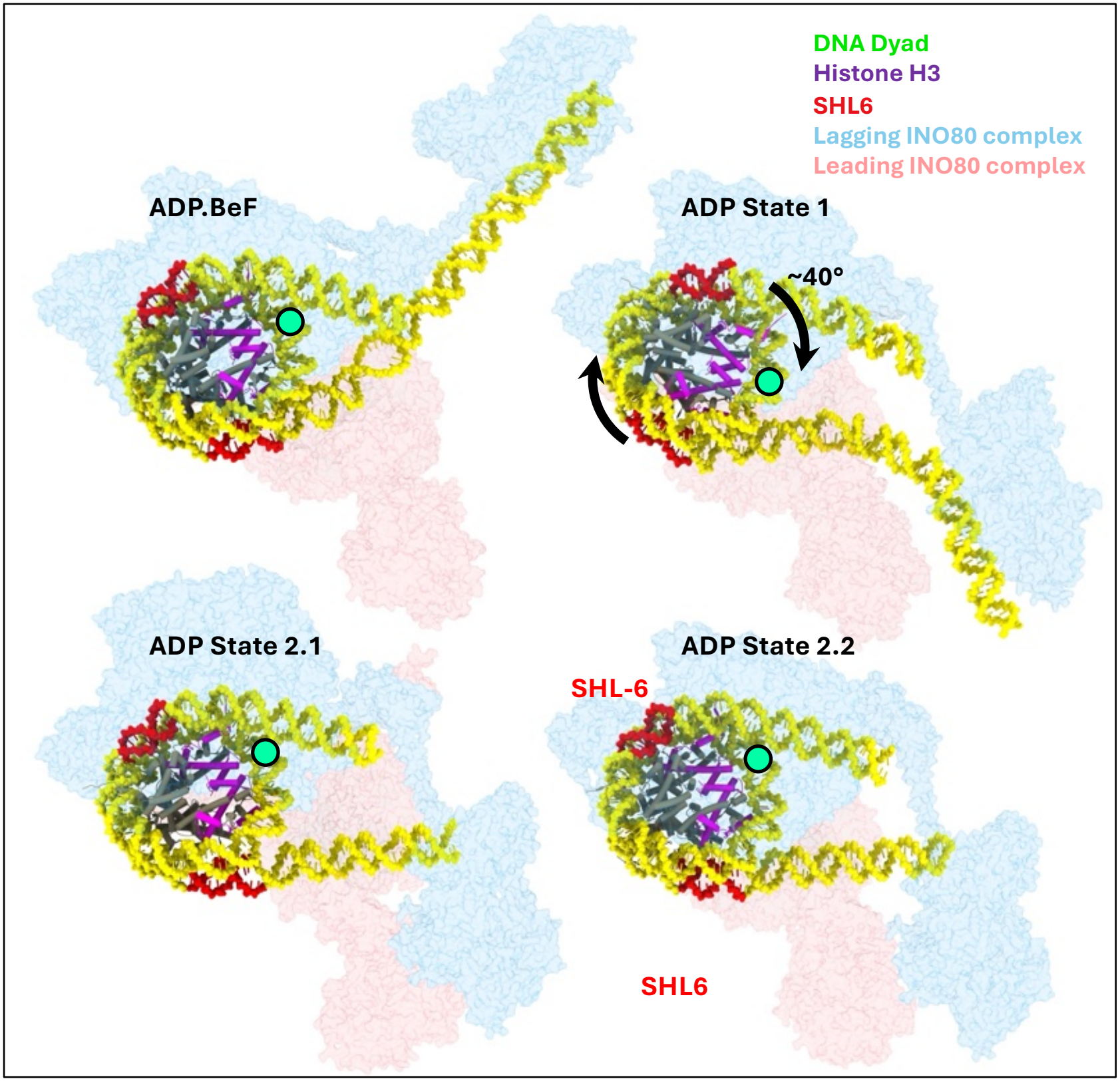
– Nucleosome conformations in each of the four states. The nucleosome in ADP State 1 is rotated by ∼40 degrees compared to the other states, but the path taken by the DNA wrap is very similar in all three ADP states.

**Table S1.** Cryo-EM data collection, refinement and validation statistics

|  | INO80(dimer)-nucleosome ADP.BEF (EMDB-59394) (PDB 33EI) | INO80(dimer)-nucleosome in state 1 with ADP (EMDB-59395) (PDB 33EJ) | INO80(dimer)-nucleosome in state 2.1 with ADP (EMDB-59398) (PDB 33EM) | INO80(dimer)-nucleosome in state 2.2 with ADP (EMDB-59396) (PDB 33EK) |
|---|---|---|---|---|
| **Data collection and processing** |  |  |  |  |
| Magnification | 80,000 | 80,000 | 80,000 | 80,000 |
| Voltage (kV) | 300 | 300 | 300 | 300 |
| Electron exposure (e<sup>−</sup>/Å<sup>2</sup>) | 41 | 50 | 50 | 50 |
| Defocus range (µm) | -0.3 to -1.7 | -0.3 to -1.7 | -0.3 to -1.7 | -0.3 to -1.7 |
| Pixel size (Å) | 1.1 | 1.08 | 1.08 | 1.08 |
| Symmetry imposed | C1 | C1 | C1 | C1 |
| Initial particle images (no.) | 2,700,910 | 1,245,441 | 1,245,441 | 1,245,441 |
| Final particle images (no.) | 123,591 | 143,618 | 74,172 | 64,737 |
| Map resolution (Å) | 3.5 to 8.0 | 3.6 to 9.0 | 3.4 to 10.1 | 3.5 to 9.9 |
| FSC threshold | 0.143 | 0.143 | 0.143 | 0.143 |
| Map resolution range (Å) | < 3 .5 to > 11.5 | < 3 .5 to > 11.5 | < 3 .5 to > 11.5 | < 3 .5 to > 11.5 |
| **Refinement** |  |  |  |  |
| Initial model used (PDB code) | 7ZI4, AlphaFold | 7ZI4, AlphaFold | 7ZI4, AlphaFold | 7ZI4, AlphaFold |
| Model resolution (Å) | 3.5 to 8.0 | 3.6 to 9.0 | 3.4 to 10.1 | 3.5 to 9.9 |
| FSC threshold | 0.143 | 0.143 | 0.143 | 0.143 |
| Model resolution range (Å) | 3.5 to 8.0 | 3.6 to 9.0 | 3.4 to 10.1 | 3.5 to 9.9 |
| Map sharpening B factor (Å<sup>2</sup>) | -10 to -30 | -10 to -30 | -10 to -30 | -10 to -30 |
| **Model composition** |  |  |  |  |
| Non-hydrogen atoms | 101397 | 98154 | 97568 | 98432 |
| Protein residues | 11853 | 11449 | 11605 | 11718 |
| Nucleotide | 474 | 474 | 388 | 388 |
| Ligands | 16 | 15 | 16 | 16 |
| **B factors (Å<sup>2</sup>)** |  |  |  |  |
| Protein (mean) | 197.25 | 368.98 | 413.29 | 327.82 |
| Nucleotide (mean) | 528.55 | 487.91 | 449.33 | 412.24 |
| Ligand (mean) | 177.38 | 214.20 | 258.33 | 277.67 |
| **R.m.s. deviations** |  |  |  |  |
| Bond lengths (Å) | 0.004 | 0.006 | 0.006 | 0.006 |
| Bond angles (°) | 0.894 | 1.014 | 0.876 | 0.956 |
| **Validation** |  |  |  |  |
| MolProbity score | 1.99 | 1.98 | 1.96 | 1.84 |
| Clashscore | 15.41 | 14.79 | 14.58 | 12.97 |
| Poor rotamers (%) | 1.02 | 1.11 | 0.85 | 0.97 |
| **Ramachandran plot** |  |  |  |  |
| Favored (%) | 95.83 | 96.07 | 95.79 | 96.63 |
| Allowed (%) | 3.92 | 3.75 | 4.06 | 3.20 |
| Disallowed (%) | 0.25 | 0.19 | 0.15 | 0.17 |

